# A *de novo Syntabulin* variant identified in an individual with autism causes synaptic and behavioral dysfunction by disrupting kinesin-1-dependent presynaptic cargo transport

**DOI:** 10.64898/2026.11.24.768961

**Authors:** Gui-Jing Xiong, Joseph C. Roney, Xiu-Tang Cheng, Zu-Hang Sheng

**Affiliations:** Synaptic Function Section, National Institute of Neurological Disorders and Stroke (NINDS), National Institutes of Health, Room 2B-215, 35 Convent Drive, Bethesda, Maryland 20892-3706, USA

**Keywords:** Syntabulin, STB-R178Q, axonal transport, presynaptic cargo transport, kinesin-1, Bassoon, synaptic dysfunction, neurodevelopmental disorders, autism spectrum disorder, synaptic and behavioral dysfunction, synapse assembly, synaptic density

## Abstract

Neurodevelopmental disorders (NDDs), including autism spectrum disorders (ASDs), are characterized by impaired synaptic connectivity and function. Although synapse assembly and maintenance require long-range delivery of synaptic components, whether defective presynaptic cargo transport contributes directly to ASD-associated synaptic and behavioral dysfunction remains poorly understood. Addressing this question is challenging because kinesin motors transport diverse cargos and organelles, making it difficult to distinguish selective defects in presynaptic cargo delivery from broader neuronal transport disruptions. Here, we address this gap using a CRISPR/Cas9-generated knock-in mouse model carrying a rare *de novo Syntabulin R178Q* variant identified in an individual with ASD. Syntabulin (STB) is a kinesin-1 adaptor that mediates anterograde axonal transport of presynaptic cargos. We show that STB-R178Q selectively impairs anterograde transport of Bassoon-containing presynaptic cargos while sparing retrograde transport and intrinsic neuronal excitability, resulting in reduced synapse density and impaired dendritic spine maturation. Mechanistically, STB-R178Q weakens the STB-kinesin-1 interaction. *Stb-R178Q* mice exhibit impaired synaptic transmission and long-term synaptic plasticity in acute brain slices, deficits in social novelty recognition, increased anxiety- and depressive-like behaviors, and sex-dependent alterations in repetitive behaviors. Expression of wild-type STB or enhancement of kinesin-1 activity rescues presynaptic cargo transport and synaptic defects in *Stb-R178Q* neurons. Together, these findings establish a mechanistic link between selective disruption of presynaptic cargo transport and ASD-associated synaptic and behavioral dysfunction *in vivo*.

**Significance statement:** A Syntabulin mutation identified in an individual with autism disrupts kinesin-1-dependent presynaptic cargo transport, establishing a causal linking between axonal transport defects and autism-related synaptic dysfunction and behavioral abnormalities.

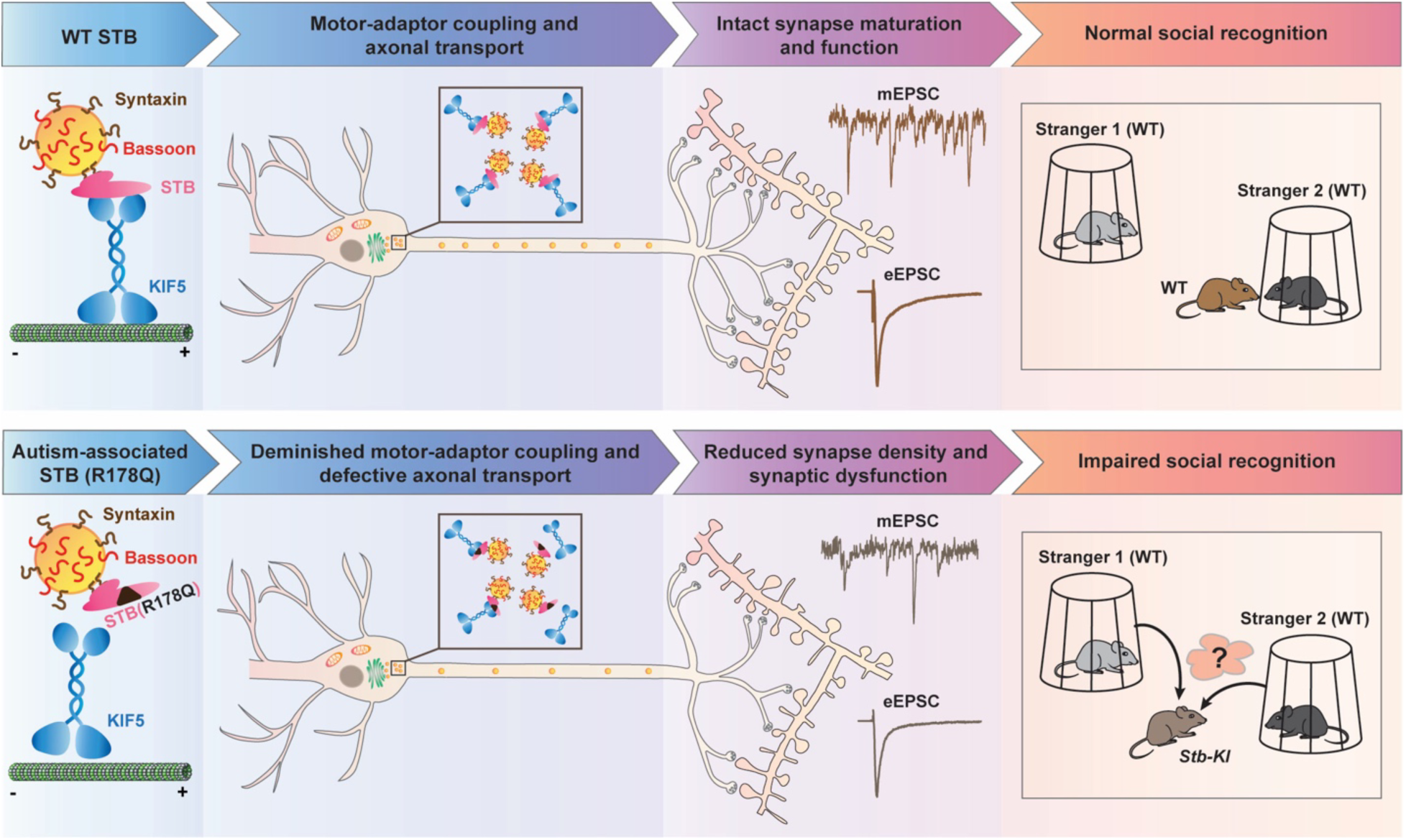

## Introduction

The fidelity of neural circuit assembly and function depends on the precise delivery and organization of molecular components at developing and mature synapses (Rizalar et al., 2021; Sudhof, 2021). Because presynaptic terminals are often located far from the neuronal soma, their assembly, maturation, and maintenance require long-range, microtubule-based axonal transport mediated by kinesin motors and specific adaptors that deliver presynaptic cargos to distal axons (Guedes-Dias and Holzbaur, 2019; Petzoldt, 2023). A major destination of this transport is the presynaptic active zone (AZ), a specialized macromolecular structure that organizes synaptic vesicle (SV) docking, priming, and neurotransmitter release (Emperador-Melero and Kaeser, 2020; Sudhof, 2012). Key AZ scaffolding proteins, including Bassoon and Piccolo, are transported from the soma in precursor organelles commonly referred to as Piccolo-Bassoon transport vesicles (PTVs) (Dresbach et al., 2006; Maas et al., 2012; Shapira et al., 2003). Disruption of this transport pathway can compromise presynaptic assembly and the maintenance of functional synaptic connections (Cai et al., 2007; Waites et al., 2013). Such defects are particularly relevant to neurodevelopmental disorders (NDDs), including autism spectrum disorders (ASDs), which have been associated with impaired synaptic connectivity and function (Xiong and Sheng, 2024; Zoghbi and Bear, 2012). Although ASD-associated genes are highly heterogeneous, many encode proteins involved in synaptic organization and function, with prominent representation among postsynaptic components including postsynaptic scaffolds, receptors, and adhesion molecules (Bourgeron, 2015; De Rubeis et al., 2014; Satterstrom et al., 2020). These genes converge on pathways regulating synapse formation, organization, and plasticity, highlighting synaptic dysfunction as a central pathogenic mechanism (Baudouin et al., 2012; de la Torre-Ubieta et al., 2016; Pagani et al., 2026). Despite extensive investigation of postsynaptic mechanisms, the contribution of presynaptic cargo transport to ASD pathogenesis remains comparatively underexplored.

A key unresolved question is whether a disease-associated mutation that disrupts motor-cargo coupling can impair presynaptic cargo transport and thereby lead to synaptic, circuit, and behavioral dysfunction *in vivo*. Addressing this question is challenging because kinesin motors transport diverse neuronal cargos and organelles (Hirokawa et al., 2010; Maday et al., 2014; Yildiz, 2025), and direct perturbation of motor function can produce widespread trafficking defects that obscure cargo-specific defects (Chiba et al., 2023; Hurd and Saxton, 1996; Kalantari and Filges, 2020). Thus, a critical unmet need is a genetic model in which a disease-associated mutation selectively disrupts presynaptic cargo delivery while preserving other major neuronal transport pathways. Such a model would enable the consequences of selective presynaptic transport disruption to be traced from molecular mechanism to synaptic function, circuit integrity, and behavior *in vivo*.

Syntabulin (STB) is a kinesin-1 adaptor that couples KIF5 motors to presynaptic cargos and mediates their anterograde transport along axons (Su et al., 2004). We previously demonstrated that loss of STB disrupts presynaptic cargo transport, impairing synapse formation and maintenance, as well as synaptic transmission and plasticity (Cai et al., 2007). Emerging human genetic evidence has implicated mutations in *SYBU*, which encodes STB, in NDDs. Notably, a rare *de novo* missense variant in *SYBU* (c.176G>A; p.R59Q in humans, corresponding to p.R178Q in mice) was identified in an individual with autism (Herman et al., 2016). This variant affects a highly conserved residue within the KIF5-binding domain. More recently, a second ASD-associated *SYBU* missense variant (c.209G>A; p.S70N) was identified in a male with ASD (Natividad Avila et al., 2026), further supporting a potential link between STB dysfunction and ASD. In our previous studies, exogenous overexpression of STB-R178Q failed to rescue transport defects in STB-deficient neurons (Xiong et al., 2021). However, whether this mutation is sufficient to disrupt presynaptic cargo transport and synapse maintenance under endogenous conditions *in vivo*, and whether these defects propagate to synaptic, circuit, and behavioral dysfunction, remain unknown. Thus, the R178Q variant provides a unique genetic opportunity to determine whether selective disruption of STB-kinesin-1 coupling and presynaptic cargo delivery causes autism-like synaptic and behavioral dysfunction *in vivo*.

Here, we generated a CRISPR/Cas9-engineered *stb-R178Q* knock-in (*Stb-KI*) mouse model to investigate the physiological consequences of impaired anterograde presynaptic cargo transport. Combining live-cell imaging, molecular analyses, synaptic physiology, and behavioral assessments, we examined how this mutation affects presynaptic cargo trafficking and synaptic function under endogenous conditions. We identify impaired STB–kinesin-1 coupling as the underlying molecular defects. We further demonstrate that selective disruption of this transport pathway compromises synaptic organization and function, with downstream consequences for behavior. Notably, restoration of wild-type STB or enhancement of kinesin-1 activity ameliorates transport and synaptic defects, supporting a functional relationship between impaired presynaptic cargo delivery and neuronal dysfunction. These findings establish STB-dependent presynaptic cargo trafficking as an important determinant of synaptic and circuit integrity and provide a framework for understanding how disease-associated mutations in axonal transport machinery contribute to ASD and broader NDD pathogenesis.

## Results

### Generation of *STB-R178Q* knock-in (*Stb-KI*) mice

STB expression peaks during early postnatal brain development, a period of active synaptogenesis, and declines with maturation. The syntabulin gene (*SYBU*) is located within the chromosome 8q22–24 region previously implicated in autism susceptibility. Whole-exome sequencing subsequently identified a rare *de novo* missense variant in *SYBU* (c.176G>A; p.R59Q in humans, corresponding to p.R178Q in mice) in an individual with ASD (Herman et al., 2016). This variant affects a highly conserved residue within the KIF5-binding domain of STB. More recently, a second ASD-associated *SYBU* missense variant (c.209G>A; p.S70N) was reported in a male with ASD (Natividad Avila et al., 2026), providing additional support for a potential link between STB dysfunction and ASD.

To determine whether the R178Q variant disrupts synaptic function and contributes to autism-like behavioral abnormalities *in vivo*, we generated a CRISPR/Cas9-engineered *Stb-R178Q* knock-in (*Stb-KI*) mouse model. Founder animals carrying the R178Q mutation were identified by genotyping and bred with wild-type (WT) mice to establish stable heterozygous lines (**Supplemental Figure 1**). This model provides a genetic approach to investigate how a disease-associated mutation in a kinesin-1 adaptor selectively affects presynaptic cargo transport and how impaired cargo delivery influences synaptic formation, function, and mouse behavior *in vivo*.

### STB-R178Q disrupts anterograde presynaptic cargo transport and synapse formation

Bassoon is a key active zone (AZ) scaffolding protein and one of the earliest presynaptic components delivered to nascent presynaptic terminals. It is transported in PTVs containing multiple presynaptic proteins, thereby supporting presynapse assembly and maintenance. To assess presynaptic cargo transport, we tracked GFP-Bassoon dynamics in cultured cortical neurons derived from WT and *Stb-KI* embryos (E18). Time-lapse imaging revealed robust bidirectional transport in WT axons, with a pronounced anterograde bias (approximately 2:1 anterograde-to-retrograde ratio) at 5-6 days *in vitro* (DIV5-6) (**Figure 1A**). In contrast, *Stb-KI* neurons exhibited a selective reduction in anterograde transport (∼40% decrease; *P* < 0.0001), whereas retrograde transport was unchanged (*P* = 0.144) (**Figure 1B**). Consequently, the net anterograde flux of Bassoon-containing cargos into distal axons was significantly reduced in *Stb-KI* neurons (*P* = 0.0006) (**Figure 1C**). These results demonstrate that the STB-R178Q mutation selectively impairs anterograde transport of presynaptic cargos without detectably affecting their retrograde trafficking.

**Figure 1.**
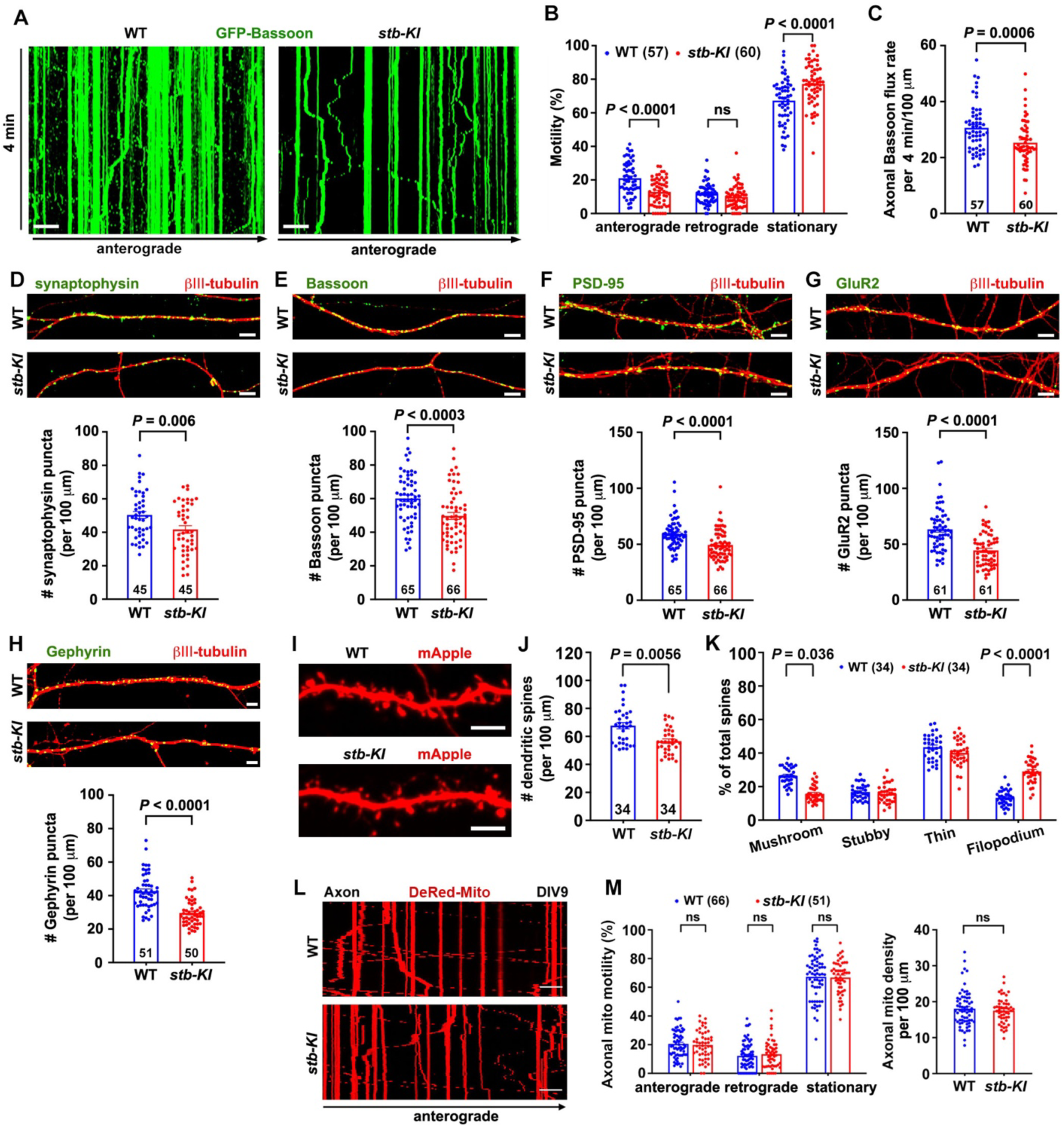
*Stb-KI* neurons exhibit impaired presynaptic cargo transport and synaptic deficits but preserved axonal mitochondrial transport. (**A–C**) Representative kymographs (**A**) and quantification (**B, C**) of axonal transport of GFP-Bassoon-labeled presynaptic cargos. Embryonic cortical neurons were transfected with GFP-Bassoon at DIV2 and imaged live at DIV6. Time-lapse imaging was performed for 4 min (120 frames acquired at 2-s intervals). In WT neurons, motile Bassoon-containing cargos exhibited a pronounced anterograde bias, with an approximately 2:1 anterograde-to-retrograde transport ratio. In *Stb-KI* neurons, anterograde transport was selectively reduced by ∼40% (from 21% in WT to 12% in *Stb-KI*; *P* < 0.0001), whereas retrograde transport was unchanged (*P* = 0.144; **B**), Consequently, the net anterograde flux of Bassoon-containing cargos into distal axons was significantly reduced (*P* = 0.0006; **C**). (**D–H**) Quantification of synaptic marker density in cultured cortical neurons. *Stb-KI* neurons exhibited reduced densities of the presynaptic markers synaptophysin (**D**; *P* = 0.006) and Bassoon (**E**; *P* = 0.0003) along axons, as well as the postsynaptic markers PSD-95 (**F**; *P* < 0.0001), GluR2 (**G**; *P* < 0.0001), and gephyrin (**H**; *P* < 0.0001) along dendrites. Neurons were immunostained for the indicated synaptic markers (green) and βIII-tubulin (red) at DIV15. (**I–K**) Representative images (**I**) and quantification of dendritic spine density (**J**) and spine-type distribution (**K**) in secondary dendritic branches of WT and *Stb-KI* cortical neurons. Neurons were transfected with mApple at DIV10 and imaged at DIV19. *Stb-KI* neurons exhibited reduced spine density (**J**; *P* = 0.0056), a decreased proportion of mature mushroom-shaped spines (*P* = 0.036), and an increased proportion of immature filopodia-like spines (**K**; *P* < 0.0001). (**L, M**) Representative kymographs (**L**) and quantification (**M**) of axonal mitochondrial transport. Embryonic cortical neurons were transfected with DsRed-Mito at DIV5 and live imaged at DIV9. Time-lapse imaging was performed for 10 min (120 frames acquired at 5-s intervals). No significant differences were detected between WT and *Stb-KI* neurons in anterograde or retrograde mitochondrial motility or mitochondrial density along axons. Data are presented as mean ± SEM from three independent experiments. Sample sizes are indicated within the bars (**C–H, J**) or in parentheses (**B, M**). Statistical significance was assessed using unpaired Student’s *t*-tests. Scale bars: 10 μm (**A, L**) and 5 μm (**D–H, I**).

We next examined whether impaired presynaptic cargo delivery was associated with defects in synapse formation. Immunostaining revealed a marked reduction in synaptic marker density in *Stb-KI* neurons. Along axons, the levels of the presynaptic markers synaptophysin (*P* = 0.006, **Figure 1D**) and Bassoon (*P* = 0.0003, **Figure 1E**) were significantly reduced. Postsynaptic markers were also decreased, including PSD-95 (*P* < 0.0001, **Figure 1F**) and GluR2 (*P* < 0.0001, **Figure 1G**) at excitatory synapses, and Gephyrin (*P* < 0.0001, **Figure 1H**) at inhibitory synapses. These results indicate that impaired presynaptic cargo transport is accompanied by coordinated reductions in both presynaptic and postsynaptic markers.

To further evaluate synaptic structural integrity, we analyzed dendritic spine morphology in mature cortical neurons (DIV19). Compared with WT neurons, *Stb-KI* neurons exhibited reduced spine density (*P* = 0.011; **Figures 1I, J**) and a shift toward less mature spine morphologies, characterized by fewer mushroom-shaped spines (*P* < 0.0001) and more immature filopodia-like protrusions (*P* < 0.0001; **Figure 1K**). These findings indicate impaired dendritic spine maturation and stabilization. Together, these data demonstrate that the STB-R178Q variant selectively impairs anterograde presynaptic cargo transport and is associated with reduced synaptic marker density and defective dendritic spine maturation. Thus, disruption of STB-dependent cargo delivery is accompanied by structural synaptic deficits, providing a cellular basis for investigating its impacts on synaptic function.

### STB-R178Q preserves kinesin-1-driven axonal mitochondrial transport

To determine whether STB-R178Q selectively disrupts presynaptic cargo transport rather than broadly impairing kinesin-1-dependent axonal trafficking, we examined axonal mitochondrial transport, which is mediated by kinesin-1 through a distinct set of mitochondrial adaptors. We tracked DsRed-Mito dynamics in cultured cortical neurons derived from WT and *Stb-KI* embryos (E18). Time-lapse imaging at DIV9 revealed no significant differences between genotypes in either anterograde or retrograde mitochondrial transport and mitochondrial density along axons (**Figures 1L and 1M**). Thus, despite the shared involvement of kinesin-1, the STB-R178Q mutation selectively disrupts anterograde presynaptic cargo transport while preserving mitochondrial transport. These findings support a cargo-selective transport defect rather than a generalized impairment of kinesin-1-dependent axonal transport in *Stb-KI* neurons.

### *STB-R178Q KI* mice exhibit impaired synaptic transmission and plasticity

To determine whether the structural synaptic deficits observed in *Stb-KI* neurons translate into functional abnormalities, we examined synaptic transmission in acute brain slices from WT and *Stb-KI* mice. We first focused on the prefrontal cortex (PFC), a brain region involved in social and affective behaviors. Whole-cell recordings from layer 5 pyramidal neurons in acute PFC slices revealed significantly reduced frequencies of miniature excitatory postsynaptic currents (mEPSCs; *P* = 0.028) and miniature inhibitory postsynaptic currents (mIPSCs; *P* = 0.040) in 8-10-week-old *Stb*-*KI* mice compared with aged-matched WT controls, whereas event amplitudes were unchanged (**Figures 2A-2F**). Similarly, spontaneous EPSCs and IPSCs exhibited reduced frequencies but unchanged amplitude in *Stb-KI* mice (**Supplemental Figure 2A-2F**). These findings are consistent with reduced functional synaptic input rather than altered postsynaptic responsiveness.

**Figure 2.**
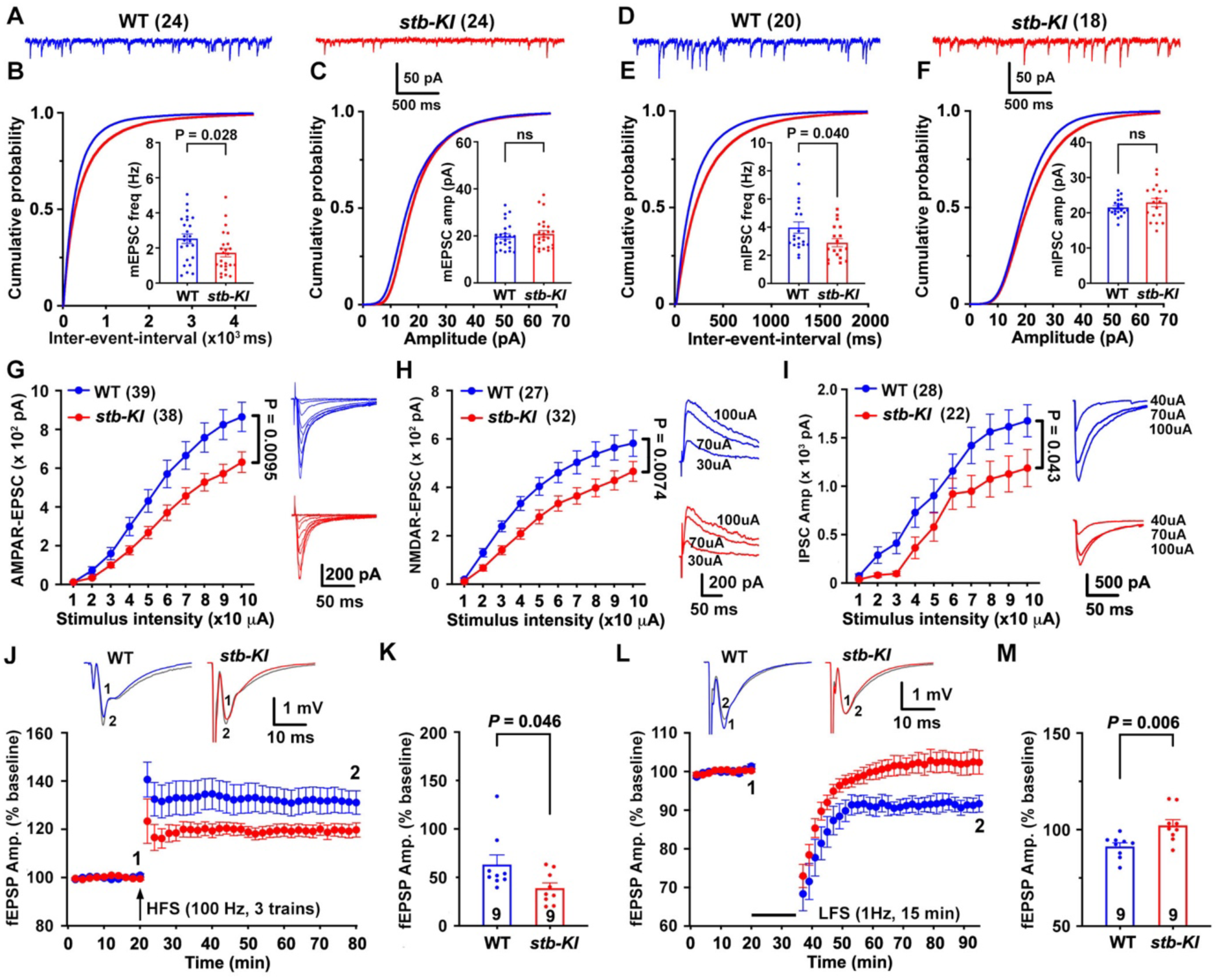
*Stb-KI* mice exhibit impaired synaptic transmission and long-term synaptic plasticity. (**A–C**) Representative mEPSC traces (**A**) and cumulative probability plots of inter-event intervals (**B**) and amplitudes (**C**) recorded from layer 5 pyramidal neurons in acute prefrontal cortex (PFC) slices from age-matched (8–10 weeks) male WT and *Stb-KI* mice. mEPSC frequency was reduced in *Stb-KI* neurons (*P* = 0.028), whereas mEPSC amplitude was unchanged. (**D–F**) Representative mIPSC traces (**D**) and cumulative probability plots of inter-event intervals (**E**) and amplitudes (**F**) recorded under the same conditions. mIPSC frequency was reduced in *Stb-KI* neurons (*P* = 0.040), whereas mIPSC amplitude was unchanged. (**G–I**) Representative evoked synaptic response traces (right) and input–output curves (left) recorded from layer 5 pyramidal neurons in the PFC following stimulation of layer 2/3 pyramidal neurons at increasing stimulus intensities. Input–output relationships were significantly reduced in *Stb-KI* mice for AMPAR-mediated EPSCs (**G**; two-way ANOVA, main effect of genotype: *F*_1,74_ = 7.081, *P* = 0.0095), NMDAR-mediated EPSCs (**H**; *F*_1,57_ = 7.703, *P* = 0.0074), and evoked IPSCs (**I**; *F*_1,48_ = 4.293, *P* = 0.0437). (**J, K**) Long-term potentiation (LTP) in the hippocampal Schaffer collateral (SC)–CA1 pathway, assessed by extracellular field recordings. Representative traces (**J**, top) were recorded before (1) and 60 min after (2) high-frequency stimulation (HFS; 100 Hz, 3 trains). Normalized fEPSP amplitudes were plotted at 2-min intervals (**J**, bottom). Summary data show reduced LTP in *Stb-KI* mice during the final 10 min after induction (**K**; *P* = 0.046). (**L, M**) Long-term depression (LTD) in the SC–CA1 pathway. Representative traces (**L**, top) were recorded before (1) and 60 min after (2) low-frequency stimulation (LFS; 1 Hz for 15 min). Normalized fEPSP slopes were plotted at 2-min intervals (**L**, bottom). Summary data show significantly attenuated LTD in *Stb-KI* mice during the final 10 min after induction (**M**; *P* = 0.006). Data are presented as mean ± SEM. Number of neurons or slices are indicated within bars; samples were collected from 3–5 mice per genotype. Statistical significance was assessed using unpaired two-tailed Student’s *t*-tests (**B, C, E, F, K, M**) or two-way ANOVA with genotype as a factor (**G–I**).

We next assessed evoked synaptic transmission. Input–output analyses revealed significantly reduced AMPAR-mediated EPSCs (*P* = 0.0095), NMDAR-mediated EPSCs (*P* = 0.0074), and evoked IPSCs (*P* = 0.0437) in *Stb-KI* mice (**Figures 2G-2I**). The downward shifts in these input-output relationships indicate impaired basal synaptic transmission. To determine whether these deficits were associated with changes in intrinsic excitability or presynaptic release probability, we examined neuronal firing properties and paired-pulse responses. Intrinsic excitability was unchanged (**Supplemental Figure 2G**) and paired-pulse ratios for both excitatory and inhibitory synaptic responses were preserved in *Stb*-*KI* mice (**Supplemental Figure 2H-2J**). The overall excitatory/inhibitory (E/I) balance was also maintained (**Supplemental Figure 2K**). Together, these results indicate that the R178Q mutation reduces basal synaptic transmission without detectably altering intrinsic neuronal excitability, short-term presynaptic release probability, or the overall E/I balance.

We next examined long-term synaptic plasticity in the hippocampal Schaffer collateral–CA1 (SC–CA1) pathway. Input–output analyses of field excitatory postsynaptic potentials (fEPSPs) revealed reduced basal synaptic responses across stimulation intensities in *Stb-KI* mice (*P* = 0.0473; **Supplemental Figure 2L**), whereas paired-pulse ratios were unchanged (**Supplemental Figure 2M**), consistent with preserved short-term presynaptic release properties. Notably, high-frequency stimulation (HFS) induced robust long-term potentiation (LTP) in WT mice, whereas *Stb-KI* mice exhibited significantly attenuated LTP during the late phase (*P* = 0.046; **Figures 2J and 2K**). Similarly, low-frequency stimulation (LFS)-induced long-term depression (LTD) was markedly impaired in *Stb-KI* mice (*P* = 0.006; **Figures 2L and 2M**). Thus, the STB-R178Q mutation compromises both basal synaptic transmission and bidirectional long-term synaptic plasticity, while leaving intrinsic excitability, short-term presynaptic release probability, and overall E/I balance largely intact.

### Reduced synaptic marker abundance and impaired spine maturation in *Stb-KI* mice

Given the reduced synaptic transmission in the PFC and impaired long-term synaptic plasticity in the hippocampal SC-CA1 pathway of *Stb-KI* mice, we next investigated whether these functional deficits are accompanied by structural and molecular alterations at synapses *in vivo*. We examined the abundance of four synaptic markers by immunofluorescence in the PFC and hippocampal CA1 regions (**Figures 3A and 3F**). Quantitation of mean fluorescence intensity revealed significant lower levels of all four synaptic markers in *Stb-KI* mice than in WT controls in both brain regions. Specifically, in the PFC, synaptophysin (*P* = 0.0021; **Figure 3B**), Bassoon (*P* = 0.0001; **Figure 3C**), PSD-95 (*P* = 0.0125; **Figure 3D**), and gephyrin (*P* = 0.0281; **Figure 3E**) were significantly reduced. Similar reductions were observed in the hippocampal CA1 region for synaptophysin (*P* = 0.0195; **Figure 3G**), Bassoon (*P* = 0.0056; **Figure 3H**), PSD-95 (*P* = 0.0062; **Figure 3I**), and gephyrin (*P* = 0.001; **Figure 3J**). These *in vivo* findings are consistent with our observations in cultured *Stb-KI* neurons, in which the abundance of the same four synaptic markers was also significantly reduced. Together, these complementary *in vitro* and *in vivo* results demonstrate that the STB-R178Q mutation is associated with reduced synaptic marker abundance across two brain regions, consistent with compromised synaptic integrity and function in *Stb-KI* mice.

**Figure 3.**
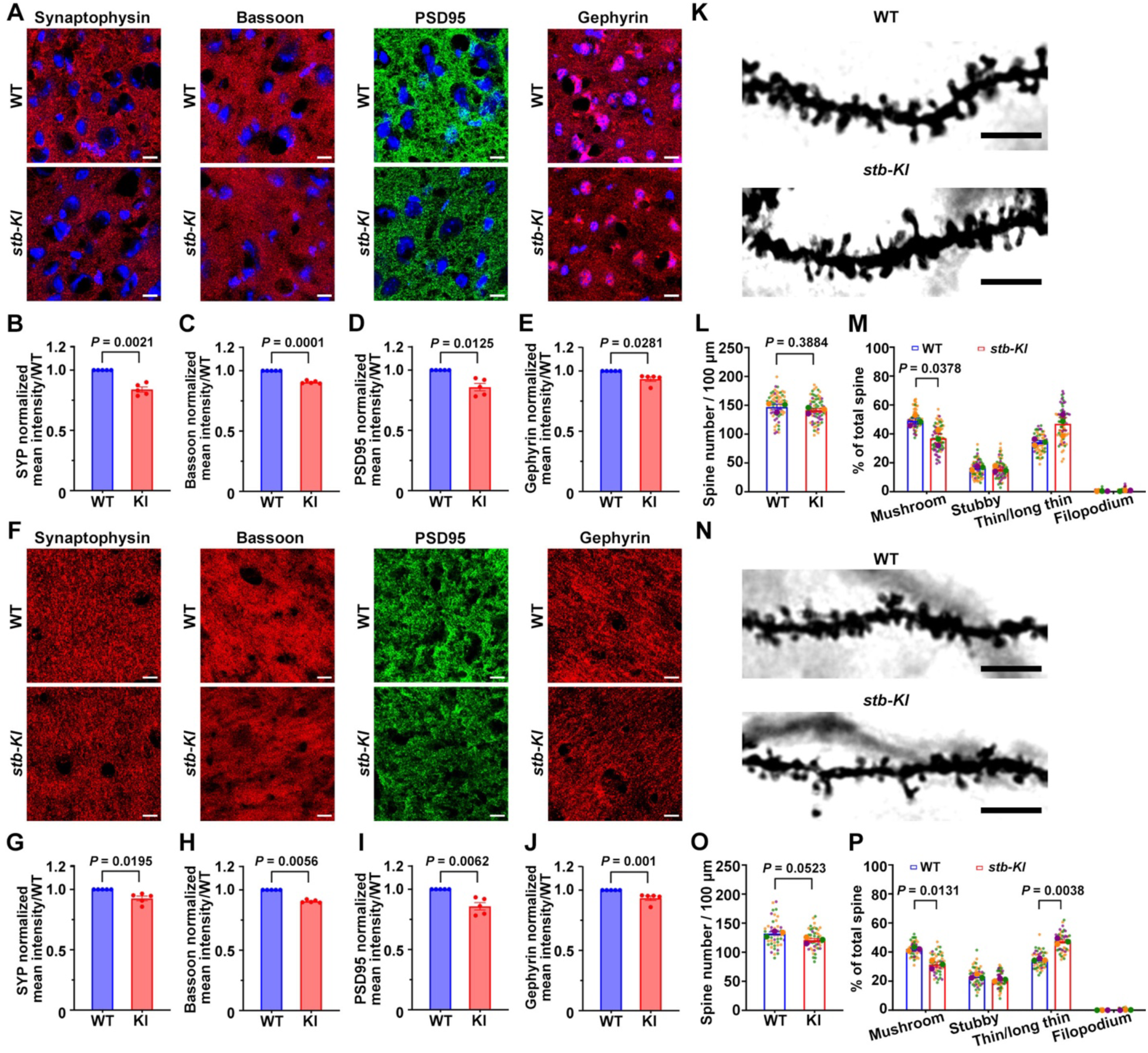
*Stb-KI* mice exhibit reduced synaptic markers abundance and impaired dendritic spine maturation in the PFC and hippocampal CA1. (**A-E**) Representative immunofluorescence images (**A**) and quantitation (**B-E**) of synaptic markers in the PFC of WT and S*tb-KI* mice. Mean fluorescence intensity was measured for each marker, and *Stb-KI* values were normalized to the corresponding WT controls within each WT-*Stb-KI* pair. For each mouse, 5-7 images were acquired from each of two brain sections. Image-level measurements were averaged within each section, and the two section-level averages were subsequently averaged to obtain single values per animal. All four synaptic markers were significantly reduced in *Stb-KI* mice compared with WT controls, including synaptophysin (B; *P* = 0.0021), Bassoon (C; *P* = 0.0001), PSD-95 (D; *P* = 0.0125), and gephyrin (E; *P* = 0.0281). **(F-J**) Representative immunofluorescence images (**F**) and quantitation (**G-J**) of four synaptic markers in the hippocampal CA1 region of WT and *Stb-KI* mice. Mean fluorescence intensity was measured for each marker, and *Stb-KI* values were normalized to the corresponding WT controls within each WT-*Stb-KI* pair. All four synaptic markers were significantly reduced in *Stb-KI* mice compared with WT controls, including synaptophysin (G; *P* = 0.0195), Bassoon (H; *P* = 0.0056), PSD-95 (I; *P* = 0.0062), and gephyrin (J; *P* = 0.001). Statistical comparisons were performed at the animal level using two-tailed Welch’s unpaired *t*-tests (*n* = 5 mice per genotype). Individual data points represent individual animals; data are presented as mean ± SEM. Scale bars: 10 μm (**A**, **F**) **(K–P**) Representative images of Golgi-stained dendritic spines in the PFC (**K**) and the hippocampal CA1 region (**N**) of WT and *Stb-KI* mice. In the PFC, total dendritic spine density was unchanged between genotypes (**L**; *P* = 0.3884), whereas the proportion of mushroom-shaped spines was significantly reduced in *Stb-KI* mice (**M**; *P* = 0.0378), consistent with impaired spine maturation. In the hippocampal CA1 region, *Stb-KI* mice showed a trend toward reduced total spine density (**O**; *P* = 0.0523) and a significant reduction in the proportion of mushroom-shaped spines (**P**; *P* = 0.0131) and increase in the proportion of thin/long thin spines (*P* = 0.0038) indicating impaired dendritic spine maturation. One dendritic branch per neuron was analyzed, with 13–30 neurons sampled per brain from three brains per genotype. Statistical comparisons were performed at the animal level using two-tailed Welch’s unpaired *t*-tests. Individual data points represent neurons; colors represent individual animal, data are presented as mean ± SEM. Scale bars: 5 μm (**K**,**N**).

We next assessed dendritic spine density and morphology of pyramidal neurons using Golgi staining (**Figures 3K and 3N**). In the PFC, total dendritic spine density was unchanged in *Stb-KI* mice compared with WT controls (*P* = 0.3884; **Figure 3L**). However, the proportion of mushroom-shaped spines was significantly reduced (*P* = 0.0378; **Figure 3M**), indicating impaired spine maturation despite preservation of overall spine density. In stratum radiatum of hippocampal CA1, total dendritic spine density showed a trend toward reduction in *Stb-KI* mice (*P* = 0.0523; **Figure 3O**). More prominently, spine morphology shifted toward a less mature phenotype, characterized by a significantly reduced proportion of mushroom-shaped spines (*P* = 0.0131) and increased proportions of thin or long thin spines (*P* = 0.0038; **Figure 3P**). These findings indicate impaired dendritic spine maturation in both the PFC and hippocampal CA1, with a more pronounced morphological shift in CA1 accompanied by a trend toward reduced overall spine density.

Collectively, the reductions in synaptic marker abundance and the impaired maturation of dendritic spines provide complementary molecular and morphological evidence of compromised synaptic integrity in *Stb-KI* mice. Together with the electrophysiological findings, these structural alterations provide an anatomical correlate of reduced synaptic transmission in the PFC and impaired long-term synaptic plasticity in the hippocampal SC–CA1 pathway. These findings suggest that defects in synaptic maintenance and maturation may contribute to the functional synaptic abnormalities observed in *Stb-KI* mice.

### STB-R178Q weakens motor-adaptor coupling and produces a loss-of-function phenotype

Because the R178Q mutation lies within the KIF5-binding domain of STB, we next investigated whether this variant disrupts STB-kinesin-1 coupling. We found that an anti-STB antibody co-precipitated less KIF5B in *Stb-KI* brain homogenates compared with WT (*P* = 0.0320; **Figures 4A** and **4B**). This finding indicates that the R178Q mutation weakens its adaptor capacity in connecting PTVs with kinesin-1 motors, providing a molecular explanation for the selective impairment of kinesin-1-dependent anterograde presynaptic cargo transport in *Stb-KI* neurons.

**Figure 4.**
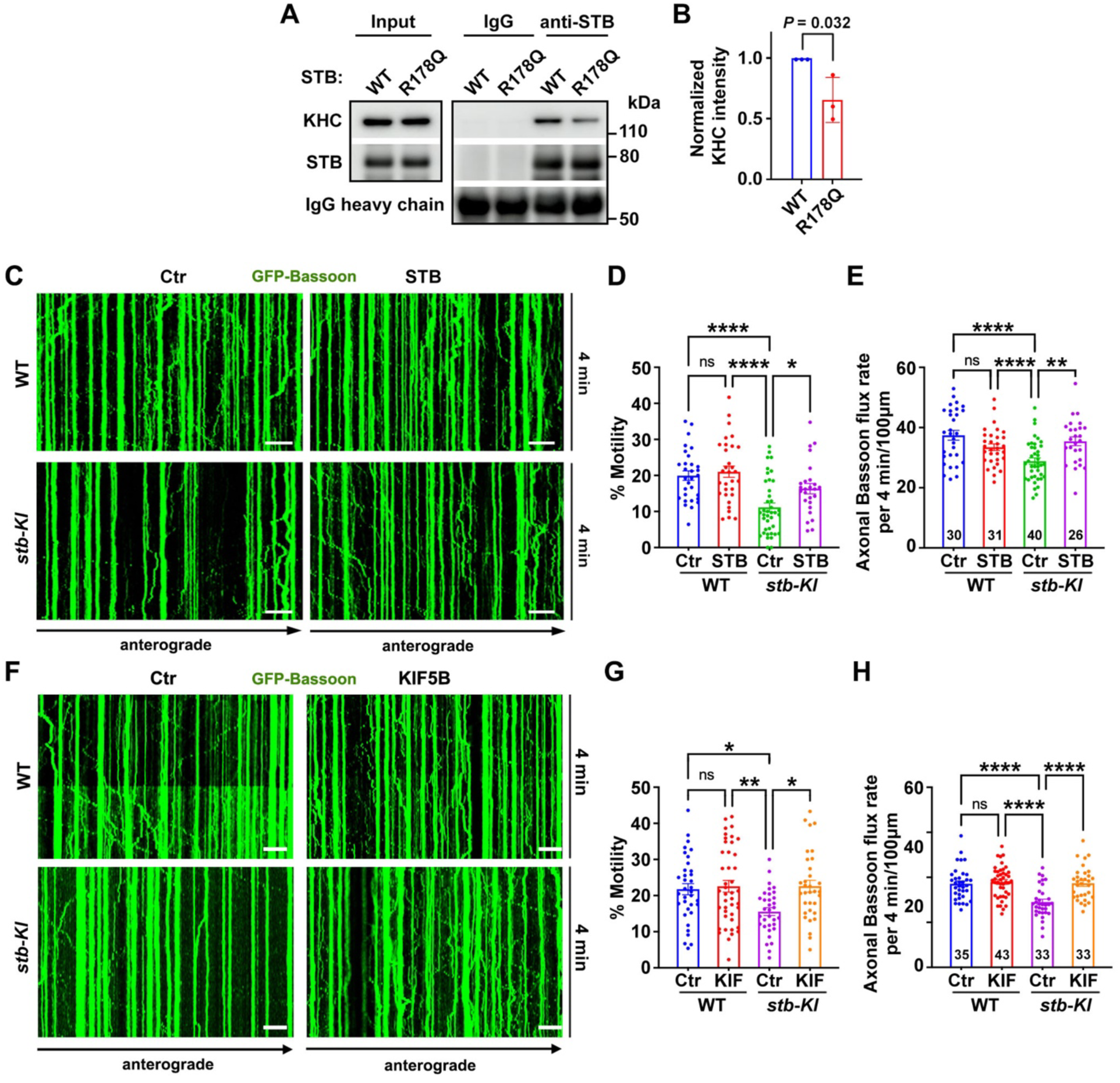
STB-R178Q weakens motor-adaptor coupling and produces a loss-of-function phenotype. (**A, B**) Co-immunoprecipitation (**A**) and quantification (**B**) showing reduced STB-KHC association in *stb-KI* mouse brain homogenates compared with WT (*P* = 0.0320). Protein band intensities were quantified using ImageJ and normalized to WT levels. Data are from three independent biological replicates (*n* = 3). Statistical significance was assessed using an unpaired two-tailed Student’s *t* test. (**C–E**) Representative kymographs (**C**) and quantification (**D, E**) of axonal transport of GFP-Bassoon-labeled presynaptic cargos in WT and *Stb-KI* cortical neurons following re-expression of WT STB. Neurons were co-transfected with GFP-Bassoon and either control vector (Ctr) or WT STB at DIV2 and imaged live at DIV5–6. Re-expression of WT STB in *Stb-KI* neurons significantly restored anterograde transport of Bassoon-containing cargos (**D**; one-way ANOVA with Tukey’s multiple-comparisons test: WT + Ctr versus *Stb-KI* + Ctr, *P* < 0.0001; *Stb-KI* + STB versus *Stb-KI* + Ctr, *P* = 0.0418) and increased net cargo flux into distal axons (**E**; WT + Ctr versus *Stb-KI* + Ctr, *P* < 0.0001; *Stb-KI* + STB versus *Stb-KI* + Ctr, *P* = 0.0029). **(F–H)** Representative kymographs (**F**) and quantification (**G, H**) of axonal transport of GFP-Bassoon-labeled presynaptic cargos in WT and *Stb-KI* cortical neurons following overexpression of KIF5B. Neurons were co-transfected with GFP-Bassoon and either control vector (Ctr) or KIF5B at DIV2 and imaged live at DIV5–6. KIF5B overexpression in *Stb-KI* neurons significantly restored anterograde transport of Bassoon-containing cargos (**G**; one-way ANOVA with Tukey’s multiple-comparisons test: WT + Ctr versus *Stb-KI* + Ctr, *P* < 0.0001; *Stb-KI* + KIF5B versus *Stb-KI* + Ctr, *P* = 0.0418) and increased net cargo flux into distal axons (**H**; WT + Ctr versus *Stb-KI* + Ctr, *P* < 0.0001; *Stb-KI* + KIF5B versus *Stb-KI* + Ctr, *P* = 0.0029). Data are presented as mean ± SD (**B**) or SEM (**D, E, G, H**) from three independent experiments; sample sizes are indicated in the graphs. Statistical significance was assessed using an unpaired two-tailed Student’s *t*-test (**B**) or one-way ANOVA followed by Tukey’s multiple-comparisons test (**D, E, G, H**). Significance levels: * *P* < 0.05; ** *P* < 0.01; *** *P* < 0.001; **** *P* < 0.0001; ns, not significant. Scale bars: 10 μm (**C, F**).

To determine whether STB-R178Q represents a loss-of-function variant, we performed rescue experiments by re-expressing WT STB in *Stb-KI* neurons. Cortical neurons were co-transfected with GFP-Bassoon and either a control vector or WT STB, followed by live imaging of axonal Bassoon-containing cargo transport. Consistent with our findings in **Figure 1**, *Stb-KI* neurons expressing the control vector exhibited markedly reduced anterograde transport of Bassoon-containing presynaptic cargos compared with WT neurons (**Figures 4C–4E**). Notably, re-expression of WT STB significantly restored anterograde transport (*P* = 0.0418) and increased the net flux of presynaptic cargos into distal axons (*P* = 0.0029). These results demonstrate that restoring STB function can rescue the transport defect caused by the R178Q mutation. Moreover, increased kinesin-1 expression similarly enhanced anterograde transport of Bassoon-containing cargos (**Figures 4F** and **4G**), further supporting impaired motor-adaptor coupling as a key molecular defect underlying the transport phenotype.

### Re-expression of WT STB rescues synaptic defects in *Stb-KI* neurons

Because kinesin-1 transports diverse cargos and organelles, we next investigated whether restoring the function of its presynaptic cargo adaptor STB could ameliorate the synaptic defects in *Stb-KI* neurons. Immunostaining revealed reduced abundance of both presynaptic and postsynaptic markers in *Stb-KI* neurons expressing the control vector. In contrast, re-expression of WT STB significantly increased the densities of the presynaptic markers synaptophysin (*P* = 0.0293; **Figure 5A**) and Bassoon (*P* < 0.0001; **Figure 5B**), as well as the postsynaptic markers PSD-95 (*P* = 0.0007; **Figure 5C**), GluR2 (*P* = 0.0004; **Figure 5D**), and gephyrin (*P* = 0.0001; **Figure 5E**). In each case, marker density in STB-expressing *Stb-KI* neurons was restored toward WT levels. We further examined dendritic spine density and morphology following WT STB re-expression in *stb-KI* cortical neurons. Neurons were labeled with mApple at DIV10 and imaged at DIV21 (**Figure 5F**). WT STB re-expression significantly increased spine density along secondary dendritic branches (*P* = 0.0289; **Figure 5G**), increased the proportion of matured mushroom-shaped spines (*P* < 0.0001), and reduced the proportion of immature filopodia-like spines (*P* = 0.0082; **Figure 5H**). These results indicate that restoring WT STB expression ameliorates deficits in dendritic spine maturation in *stb-KI* neurons. Together, these findings establish STB-R178Q as a loss-of-function variant that weakens STB–kinesin-1 coupling, impairs anterograde presynaptic cargo transport, and compromises synaptic organization. The rescue of both cargo transport and synaptic marker density by WT STB provides direct genetic evidence that these defects result from impaired STB function and supports a mechanistic link between defective motor–adaptor coupling, disrupted presynaptic cargo delivery, and synaptic dysfunction.

**Figure 5.**
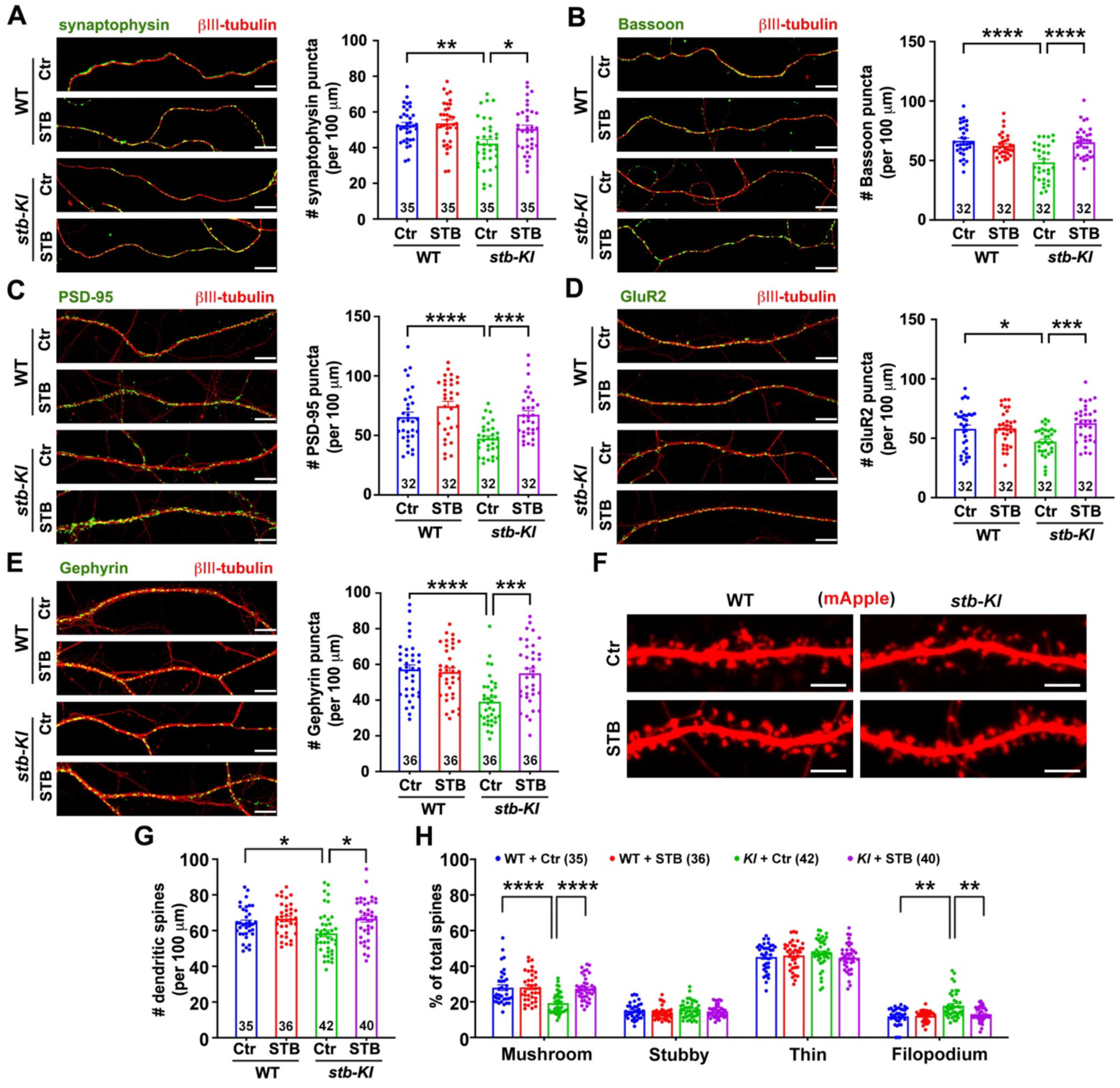
Re-expression of WT STB rescues synaptic defects in *Stb-KI* neurons. (**A-E**) Representative immunofluorescence images and quantification of synaptic marker density in WT and *Stb-KI* cortical neurons following re-expression of WT STB. Restoration of WT STB expression significantly increased the density of the presynaptic markers synaptophysin (**A;** WT + Ctr *vs. Stb-KI* + Ctr, *P* = 0.0033; *Stb-KI* + STB *vs. Stb-KI* + Ctr, *P* = 0.0293) and Bassoon (**B**; *P* < 0.0001 for both comparisons), as well as the postsynaptic markers PSD-95 (**C**; *P* = 0.0026 and *P* = 0.0007, respectively), GluR2 (**D**; *P* = 0.0251 and *P* = 0.0004, respectively), and gephyrin (**E**; *P* < 0.0001 for both comparisons). Embryonic cortical neurons were co-immunostained for the indicated synaptic markers (green) and β-III tubulin (red) at DIV15. (**F-H**) Representative images (**F**) and quantification of dendritic spine density (**G**) and spine-type distribution (**H**) in secondary dendritic branches of WT and *Stb-KI* cortical neurons following re-expression of WT STB. Neurons were transfected with mApple at DIV10 and imaged at DIV21. Re-expression of WT STB in *Stb-KI* cortical neurons significantly increased dendritic spine density (**G;** WT + Ctr *vs. Stb-KI* + Ctr, *P* = 0.0168; *Stb-KI* + STB *vs. Stb-KI* + Ctr, *P* = 0.0289), increased the proportion of mature mushroom-shaped spines (**H;** WT + Ctr *vs. Stb-KI* + Ctr, *P* < 0.0001; *Stb-KI* + STB *vs. Stb-KI* + Ctr, *P* < 0.0001), and decreased the proportion of immature filopodia-like spines (**H;** WT + Ctr *vs. Stb-KI* + Ctr, *P* = 0.0026; *Stb-KI* + STB *vs. Stb-KI* + Ctr, *P* = 0.0082). Data are presented as mean ± SEM from three independent experiments; sample sizes are indicated in the graphs. Statistical significance was assessed using one-way ANOVA followed by Tukey’s multiple-comparisons test (\**P* <0.05; \*\**P* < 0.01; \*\*\**P* < 0.001; \*\*\*\**P* < 0.0001; ns, not significant). Scale bars, 10 μm (**A**-**E**), 5 μm (**F**).

### *Stb-KI* mice display autism-relevant behavioral abnormalities

To determine whether the STB-R178Q mutation produces behavioral abnormalities *in vivo*, we performed a comprehensive behavioral assessment of male and female *Stb-KI* mice. *Stb-KI* mice were viable and fertile and exhibited normal lifespan and Mendelian inheritance. However, both male and female *Stb-KI* mice displayed reduced body weights compared with WT littermates during postnatal development (P25–P60; **Figures 6A, 6B**; two-way ANOVA: male, *P* < 0.0001; female, *P* = 0.0102). This growth deficit emerged earlier in males (P25) than in females (P35), suggesting a sex-dependent difference in developmental onset. We next assessed locomotor activity and motor coordination. Both male and female *Stb-KI* mice exhibited normal locomotion activity in the open-field test, with total distance traveled comparable to those of WT controls (**Figures 6C, 6D**). Motor coordination and balance were also preserved, as indicated by comparable latency to fall in the accelerating rotarod test (**Figures 6E, 6F**). Thus, *Stb-KI* mice exhibit preserved gross locomotor and motor coordination despite their developmental growth deficits.

**Figure 6.**
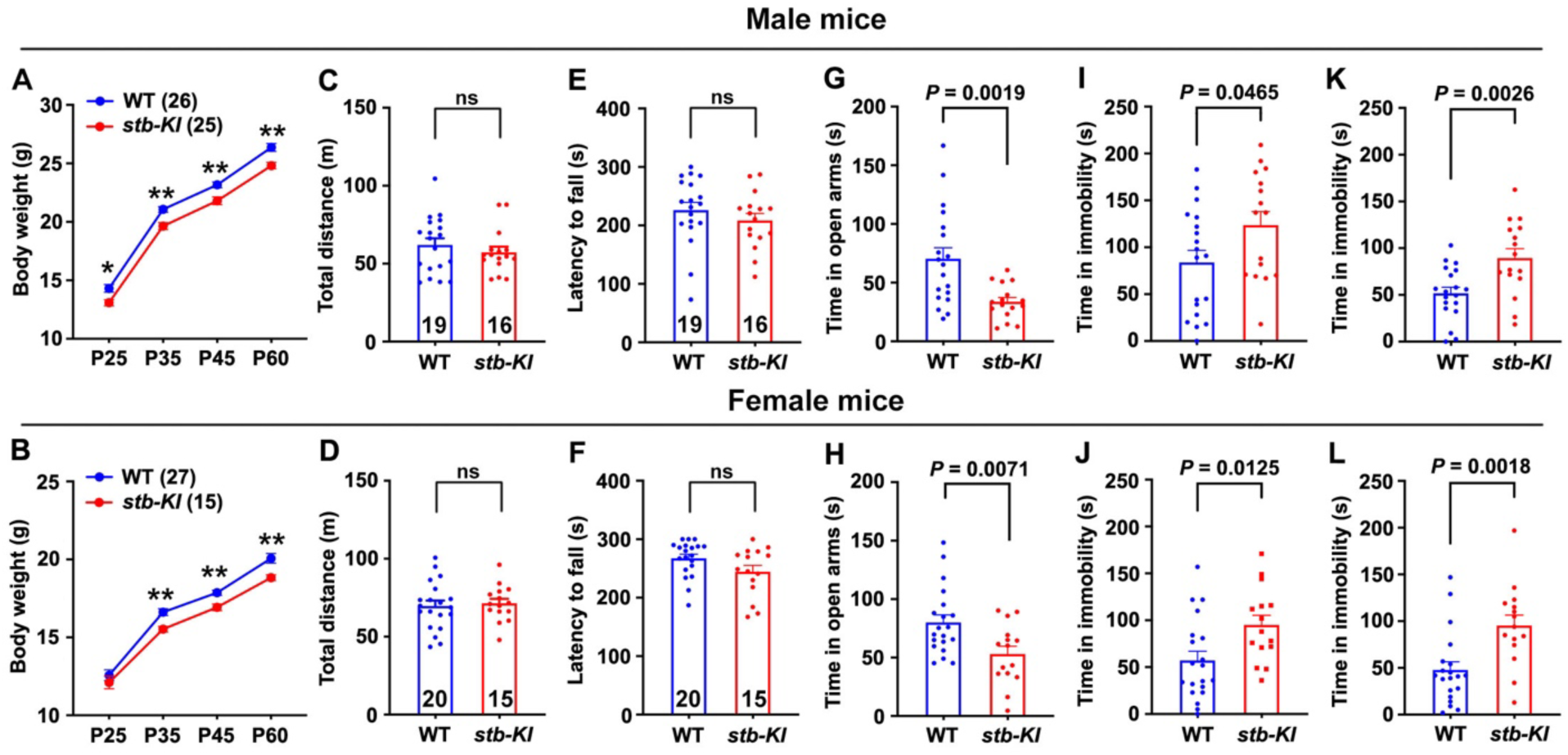
*Stb-KI* mice exhibit pronounced affective behavioral abnormalities. (**A, B**) Both male and female *Stb-KI* mice exhibited reduced body weights during postnatal development, as determined by two-way ANOVA (main effect of genotype: male (**A**), *F*₁,₄₉ = 18.99, *P* < 0.0001; female (**B**), *F*₁,₄₀ = 7.273, *P* = 0.0102). (**C, D**) Locomotor activity, assessed by total distance traveled in the open-field test, was unchanged in male (**C**) and female (**D**) *Stb-KI* mice. (**E, F**) Motor coordination, assessed by latency to fall in the accelerating rotarod test, was unaffected in male (**E**) and female (**F**) *Stb-KI* mice. (**G, H**) Male (**G**) and female (**H**) *Stb-KI* mice exhibited increased anxiety-like behavior, as indicated by reduced time spent in the open arms of the elevated plus maze (males, *P* = 0.0019; females, *P* = 0.0071). (**I–L**) Both male and female *Stb-KI* mice exhibited increased immobility time in the tail suspension test (males (**I**), *P* = 0.0465; females (**J**), *P* = 0.0125) and forced swim test (males (**K**), *P* = 0.0026; females (**L**), *P* = 0.0018), consistent with depressive-like behavioral phenotypes. Data are presented as mean ± SEM; number of mice are indicated in the graphs. Statistical significance was assessed using unpaired two-tailed Student’s *t*-tests or two-way ANOVA (ns, not significant).

Despite these preserved motor functions, *Stb-KI* mice exhibited pronounced affective behavioral abnormalities. In the elevated plus maze, both male (*P* = 0.0019) and female (*P* = 0.0071) *Stb-KI* mice spent significantly less time in the open arms than WT controls, consistent with increased anxiety-like behavior (**Figures 6G, 6H**). Similarly, *Stb-KI* mice exhibited increased immobility in both the tail suspension test (male, *P* = 0.0465; female, *P* = 0.0125; **Figures 6I, 6J**) and forced swim test (male, *P* = 0.0026; female, *P* = 0.0018; **Figures 6K, 6L**), consistent with depressive-like behavioral phenotypes.

We next examined social behavior using the three-chamber assay to assess sociability and social novelty recognition (**Figure 7A**). During the sociability phase, both WT and *Stb-KI* mice of both sexes preferentially interacted with a conspecific (stranger 1, S1) rather than the empty chamber, indicating preserved sociability (**Figures 7B, 7C**). In contrast, during the social novelty phase, WT mice preferentially interacted with a novel conspecific (stranger 2, S2), whereas *Stb-KI* mice failed to show this preference, spending comparable amounts of time with S1 and S2 (male, *P* = 0.181; female, *P* = 0.647). Direct interaction analysis similarly revealed no significant preference for the novel S2 mouse over S1 in either male (*P* = 0.189) or female (*P* = 0.34) *Stb-KI* mice (**Figures 7D, 7E**), further supporting impaired social novelty recognition. In addition, male *Stb-KI* mice exhibited increased repetitive self-grooming compared with WT controls (*P* = 0.029), whereas female *Stb-KI* mice showed no significant difference (*P* = 0.303; **Figures 7F, 7G**), indicating a sex-dependent alteration in repetitive behavior.

**Figure 7.**
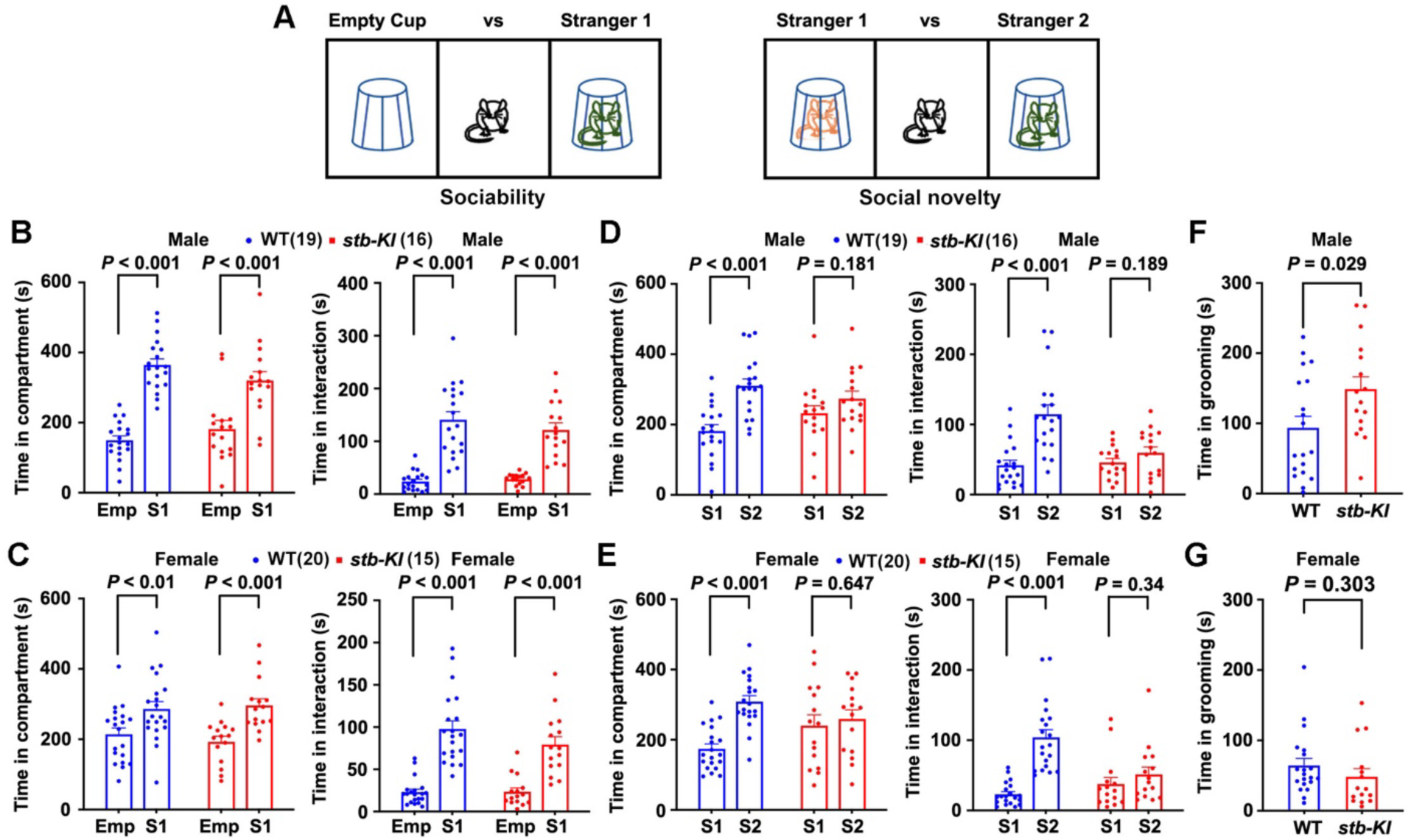
*Stb-KI* mice exhibit impaired social novelty preference and sex-dependent alterations in repetitive behavior. (**A**) Schematic of the three-chamber social interaction assay. (**B, C**) Male and female *Stb-KI* mice (8–10 weeks) exhibited preserved sociability, as indicated by a preference for the chamber containing a conspecific (stranger 1, S1) over the empty chamber (Emp). Time spent in each chamber (left panels) and time spent in close interaction with S1 (right panels) are shown. For chamber preference, males: WT, S1 vs. Emp, *P* < 0.001; *Stb-KI*, *P* < 0.001; females: WT, *P* = 0.01; *Stb-KI*, *P* < 0.001. For close interaction, males: WT, *P* < 0.001; *Stb-KI*, *P* < 0.001; females: WT, *P* < 0.001; *Stb-KI*, *P* < 0.001. (**D, E**) Male and female *Stb-KI* mice showed a loss of preference for social novelty. WT mice preferentially interacted with the novel conspecific (stranger 2, S2) over the familiar conspecific (S1) (males and females, *P* < 0.001), whereas *Stb-KI* mice showed no significant preference between S1 and S2 (males, *P* = 0.181; females, *P* = 0.647) (left panels). Consistent with this finding, *Stb-KI* mice showed no significant preference for close interaction with S2 over S1 (males, *P* = 0.189; females, *P* = 0.34) (right panels). (**F, G**) Male, but not female, *Stb-KI* mice exhibited increased repetitive self-grooming (males, *P* = 0.029; females, *P* = 0.303). Data are presented as mean ± SEM; number of mice are indicated in the graphs. Statistical significance was assessed using unpaired two-tailed Student’s *t*-tests.

Collectively, these findings reveal a spectrum of autism-relevant behavioral abnormalities in *Stb-KI* mice, including impaired social novelty recognition, increased anxiety- and depressive-like behaviors, and male-specific increases in repetitive self-grooming, despite preserved gross motor function and sociability. These results extend the consequences of the STB-R178Q mutation from defective presynaptic cargo transport and synaptic dysfunction to behavioral abnormalities *in vivo*, supporting a link between impaired STB-dependent presynaptic trafficking and behavioral phenotypes relevant to autism.

## Discussion

Long-range axonal transport is essential for maintaining neuronal connectivity and synaptic function, yet how selective defects in presynaptic cargo trafficking contribute to neurodevelopmental disorders remains poorly understood. Here, using a CRISPR/Cas9-generated knock-in mouse model carrying the *de novo stb-R178Q* variant identified in an individual with autism, we establish a mechanistic link between defective presynaptic cargo transport and synaptic and behavioral dysfunction. We demonstrate that this *Stb* variant selectively impairs anterograde transport of Bassoon-containing presynaptic cargos while sparing their retrograde transport, axonal mitochondrial motility, and intrinsic neuronal excitability. Mechanistically, the mutation weakens the motor-adaptor interaction between kinesin-1 and STB, compromising kinesin-1-dependent presynaptic cargo delivery to developing synapses. These transport defects are accompanied by reduced synaptic marker abundance and impaired dendritic spine maturation consistently observed in both *in vitro* and *in vivo* nerve systems, diminished basal synaptic transmission, and impaired long-term synaptic plasticity. Importantly, re-expression of WT STB or enhancement of kinesin-1 activity restores presynaptic cargo transport, while STB re-expression also rescues synaptic deficits, providing complementary genetic and functional evidence that weakened STB-kinesin-1 coupling underlies these phenotypes. At the behavioral level, *Stb-KI* mice exhibit impaired social novelty recognition, increased anxiety- and depressive-like behaviors, and sex-dependent alterations in repetitive behavior. Together, these findings establish a direct molecular link between a defined presynaptic cargo transport defect and synaptic dysfunction, providing an *in vivo* framework for understanding how disruption of presynaptic cargo-specific axonal trafficking may contribute to autism-relevant behavioral abnormalities.

### Selective disruption of presynaptic cargo transport by an STB variant identified in an autistic individual

A major challenge in defining the contribution of axonal transport defects to neurodevelopmental disorders is the broad cargo repertoire of molecular motors. Kinesin-1, for example, transports diverse cargos and organelles, including mitochondria and lysosomes (Hirokawa et al., 2010; Pilling et al., 2006; Rosa-Ferreira and Munro, 2011). Consequently, genetic perturbation of kinesin-1 itself can broadly affect neuronal development, cellular homeostasis, and energy metabolism (Charng et al., 2016; de Ligt et al., 2012; Kalantari and Filges, 2020; Poirier et al., 2013), making it difficult to distinguish phenotypes arising from selective impairment of presynaptic cargo delivery from those caused by generalized transport dysfunction. Our findings address this challenge by targeting STB, a motor adaptor that couples Bassoon-containing presynaptic cargos to kinesin-1. The selective reduction in anterograde Bassoon transport in *Stb-KI* neurons, together with preserved retrograde Basson transport, axonal mitochondrial trafficking, and intrinsic neuronal excitability, demonstrates that a mutation in a cargo-specific motor adaptor can selectively compromise presynaptic cargo delivery without broadly disrupting neuronal transport.

Our biochemical and imaging analyses further reveal the molecular basis of this selective transport defect. The R178Q mutation resides within the KIF5-binding region of STB and weakens the STB–kinesin-1 coupling, resulting in reduced kinesin-1 recruitment to Bassoon-containing cargos. Thus, STB-R178Q compromises the coupling of presynaptic cargos to their anterograde motor. Consistent with this notion, increased KIF5B expression enhances anterograde Bassoon transport in *Stb-KI* neurons, supporting impaired motor recruitment as a limiting step in this pathway. Moreover, re-expression of WT STB restores presynaptic cargo transport and synaptic marker abundance, providing complementary evidence that the R178Q variant impairs normal STB function. Together, these findings establish weakened STB–kinesin-1 coupling as a molecular mechanism underlying the selective transport defect and support the classification of R178Q as a loss-of-function variant. This distinction is important because it identifies the motor–adaptor interface as a potential point of vulnerability through which disease-associated mutations can disrupt a specific axonal transport pathway while preserving other essential kinesin-1-dependent functions. More broadly, our findings provide an experimental framework for dissecting how defects in cargo-specific axonal transport pathways contribute to synaptic development and function without directly perturbing the motor machinery itself.

### Defective presynaptic cargo transport impairs synaptic organization and plasticity

Our findings further demonstrate that impaired presynaptic cargo delivery has consequences extending beyond axonal transport. Bassoon is an essential active-zone scaffolding protein required for presynaptic organization and function (Davydova et al., 2014; Montenegro-Venegas et al., 2022; Mukherjee et al., 2010; Oelschlegel et al., 2025; Waites et al., 2013), and its continuous delivery to distal axons is critical for the assembly and maintenance of functional synapses (Cai et al., 2007; Tsuriel et al., 2006). Consistent with this role, cultured *Stb-KI* neurons exhibited reduced abundance of both presynaptic and postsynaptic markers, accompanied by impaired dendritic spine maturation. Analysis of brain tissue further revealed reduced synaptic marker abundance and a lower proportion of mature dendritic spines in both the PFC and hippocampal CA1 region. These structural abnormalities were associated with reduced spontaneous and evoked synaptic transmission in acute PFC slices, whereas intrinsic neuronal excitability and paired-pulse responses remained unchanged. Notably, both excitatory and inhibitory synaptic currents were reduced without a detectable alteration in the overall E/I ratio. Together, these findings indicate that impaired presynaptic cargo delivery is associated with coordinated alterations in pre- and postsynaptic organization, reduced functional synaptic input, and impaired dendritic spine maturation.

The knock-in model further allowed us to extend these findings from cultured neurons to synaptic function in the intact brain circuits. In the hippocampal SC–CA1 pathway, *Stb-KI* mice exhibited reduced basal transmission and impaired bidirectional long-term synaptic plasticity, including reduced late-phase long-term potentiation (LTP) and attenuated long-term depression (LTD). Previous studies have similarly reported impaired CA1 LTP in Bassoon-deficient mice (Sgobio et al., 2010), supporting a role for Bassoon-dependent presynaptic organization in hippocampal synaptic plasticity. These findings are particularly relevant because long-term synaptic plasticity requires coordinated presynaptic and postsynaptic adaptations and provides a cellular mechanism for activity-dependent changes in synaptic strength. Thus, the structural abnormalities observed both in cultured neurons and in brain tissue, together with impaired synaptic transmission and plasticity in acute brain slices, suggest that defective presynaptic cargo transport compromises synaptic organization and the capacity for activity-dependent synaptic modification. Importantly, the knock-in model establishes an *in vivo* connection between a defined molecular defect in axonal cargo transport and functional synaptic abnormalities in anatomically intact brain circuits, an important advance over cell-based models alone.

### Presynaptic cargo transport defects produce autism-relevant behavioral phenotypes

The behavioral phenotypes of *Stb-KI* mice further support the functional significance of STB-dependent presynaptic cargo transport. Despite preserved locomotor activity, motor coordination, and initial social approach, mutant mice exhibited impaired social novelty preference and increased anxiety- and depressive-like behaviors. The preservation of gross motor performance makes generalized motor impairment an unlikely explanation for these behavioral abnormalities. Similar dissociations between initial social approach and social novelty preference have been reported in several autism-relevant mouse models. These include *Sam3*-deficient mice, somatostatin neuron-specific *Pten* knockout mice, and male *Chd8* halpoinsufficient mice, which exhibit preserved sociability alongside impaired social novelty preference and increased anxiety-like behavior (Cherepanov et al., 2021; Kim et al., 2017; Shin et al., 2021). These comparisons illustrate that impaired social discrimination can occur without reduced initial social approach, although the underlying mechanisms may differ across models.

A recent study of conditional Bassoon deletion in GABAergic forebrain interneurons reported reduced inhibitory synaptic function and impaired social novelty preference despite preserved sociability (Annamneedi et al., 2026). The behavioral similarities to those observed in *Stb-KI* mice are accompanied by distinct synaptic phenotypes. Whereas inhibitory synapse numbers were largely preserved in cultured Bassoon-deficient neurons, *Stb-KI* neurons exhibited developmental and functional abnormalities affecting both excitatory and inhibitory synapses. Conversely, conditional Bassoon deletion in excitatory forebrain neurons delayed dentate gyrus maturation but enhanced selected measures of learning and memory, including prolonged social memory retention (Annamneedi et al., 2018; Zoicas et al., 2026). These divergent outcomes may reflect differences in the underlying perturbations. Bassoon deletion selectively removes a key active-zone scaffold from defined synapses, whereas the STB-R178Q mutation compromises the delivery of multiple presynaptic components to distal axons and developing synapses, thus reducing mature synapse density. Consequently, impaired STB-dependent trafficking may affect a broader range of synaptic populations, producing more widespread alterations in excitatory and inhibitory synaptic organization and function.

Although altered excitation/inhibition (E/I) balance has been proposed to contribute to autism-related social dysfunction (Sohal and Rubenstein, 2019; Yizhar et al., 2011), *stb-KI* mice showed reduced excitatory and inhibitory synaptic responses without a detectable change in their measured ratio. In the *stb-KI* mice, impaired presynaptic cargo delivery affects both excitatory and inhibitory synapses, resulting in parallel reductions in synaptic marker abundance and transmission without detectable changes in the measured E/I ratio or paired-pulse responses. Importantly, an unchanged E/I ratio does not imply preserved overall synaptic function, because the ratio does not capture the absolute magnitude of synaptic transmission or reliably predict the activity of neuronal circuits (Antoine et al., 2019). Thus, our findings highlight the importance of considering absolute synaptic transmission, in addition to relative excitation and inhibition, when evaluating synaptic dysfunction in neurodevelopmental disorders. Together, these observations link an autism-associated *de novo SYBU* variant to selective disruption of presynaptic cargo transport, reduced synaptic function, and autism-relevant behavioral abnormalities.

An additional feature of the *Stb-KI* phenotype is its sex-dependent expression across behavioral and developmental measures. Although both male and female mice exhibited impaired social novelty preference and increased anxiety- and depressive-like behaviors, increased repetitive self-grooming was detected only in males. Similarly, reduced body weight emerged earlier in males than in females, indicating a sex-dependent difference in the developmental onset of this phenotype. These findings suggest that biological sex modifies the behavioral and developmental consequences of the STB-R178Q mutation, with some phenotypes shared across sexes and others showing sex-dependent expression (Litman et al., 2025). Sex-dependent differences in neurodevelopmental trajectories, synaptic maturation, hormonal regulation, and compensatory mechanisms could contribute to these divergent outcomes (Andersen et al., 2026; Pagani et al., 2026). However, our current data do not distinguish among these possibilities or establish the mechanisms underlying the observed sex differences. The *Stb-KI* model therefore provides an opportunity to investigate how biological sex modifies the consequences of disrupted presynaptic cargo transport. Future studies examining developmental trajectories and sex-specific molecular and neuronal adaptations may help explain why the same genetic perturbation produces both shared and divergent phenotypes in males and females.

### Presynaptic cargo trafficking as a point of vulnerability in neurodevelopmental disorders

An important conceptual implication of this study is that presynaptic cargo transport represents a potential point of vulnerability in neurodevelopmental disorders. Previous studies of autism-associated mechanisms have focused extensively on synaptic signaling, receptor trafficking, cytoskeletal regulation, and postsynaptic function. Our findings identify presynaptic cargo delivery as an underappreciated cellular mechanism through which genetic perturbations can compromise synaptic connectivity and function. The ability of developing neurons to continuously deliver presynaptic components over long axonal distances may therefore be an important upstream determinant of synaptic assembly, maturation, and plasticity. Thus, axonal transport is not simply a housekeeping process that sustains mature synapses; the precise regulation of cargo delivery may actively determine where and when essential synaptic components become available during neuronal development.

This study extends our previous work demonstrating that STB deficiency disrupts presynaptic cargo transport and synaptic organization by defining the consequences of a specific autism-associated STB variant *in vivo*. Unlike complete STB depletion, the knock-in model preserves endogenous STB expression while selectively weakening its interaction with kinesin-1. This genetic approach allows us to connect a defined molecular defect to selective impairment of presynaptic cargo transport and, in turn, to synaptic and behavioral abnormalities. The convergence of biochemical evidence, loss-of-function characterization, transport rescue, and restoration of synaptic marker abundance by WT STB provides complementary support for a causal role of impaired STB function in these phenotypes. Collectively, these findings advance our understanding of how disruption of cargo-specific axonal transport can contribute to neurodevelopmental dysfunction.

Several important questions remain. First, although Bassoon provides a well-defined readout of presynaptic cargo transport, STB may also coordinate the delivery of additional presynaptic components that contribute to the observed synaptic abnormalities. Second, although re-expression of WT STB restores presynaptic cargo transport and synaptic marker abundance in *stb-KI* neurons, whether restoring STB function in specific neuronal populations or during defined developmental windows can normalize synaptic and behavioral phenotypes remains to be determined. Third, the mechanistic relationship between impaired presynaptic cargo delivery and the alterations in dendritic spine maturation and postsynaptic marker abundance requires further investigation. Finally, the behavioral phenotypes of *Stb-KI* mice should be interpreted as autism-relevant features rather than a comprehensive representation of human autism spectrum disorders (ASDs). The recent identification of a second distinct *SYBU* missense variant, p.S70N, in an individual with autism provides additional human genetic context for our findings (Natividad Avila et al., 2026). Together with the functional abnormalities observed in *Stb-KI* mice carrying the corresponding p.R178Q variant, this report supports further investigation of *SYBU* as a candidate gene in autism susceptibility, although additional genetic and functional evidence will be required to establish its contribution to ASD risk. Overall, our findings establish a mechanistic framework linking a disease-associated mutation that selectively weakens kinesin-1-dependent presynaptic cargo transport to synaptic dysfunction and autism-relevant behavioral abnormalities *in vivo*.

## RESOURCE AVAILABILITY

### Materials availability

All unique reagents generated in this study are available from the corresponding author, Zu-Hang Sheng, upon reasonable request and completion of a NIH material transfer agreement (MTA).

### Data availability

All primary data supporting the findings of this study, together with the information necessary to reanalyze the data, are available from the corresponding author upon reasonable request.

## METHODS AND MATERIALS

### Generation of *Stb*-*KI* mice by CRISPR–Cas9 genome editing

To generate the *Stb-KI* mouse model carrying the STB-R59Q variant, corresponding to the R178Q substitution in mouse STB (Herman et al., 2016), we designed a single-guide RNA (sgRNA:5’-TGCTCCGCCCATGAGGGCCT-3’) and a single-stranded oligonucleotides(ssODN:5’- TTGGCATCTCCAGTCACAAGGACTCTAATTAGCACGTGTAATCCTCTTTCAGCCAGGGACCCATGGGCGGAGCAATGGAGCATCATCCCACAAGTCTGGCAGCAGCCCACCATCCCC-3’) using the DeskGen platform (https://www.deskgen.com). The specificity and cleavage efficiency of the sgRNA were validated using an *in vitro* Cas9 cleavage assay. Generation of the mouse line was performed by the Transgenic Mouse Core Facility at NHLBI, NIH. Briefly, a mixture containing sgRNA (0.6 μM), ssODN (0.5 μM), and Cas9 protein (30 ng/μl) was microinjected into C57BL/6N zygotes. Four founder (F0) mice were obtained and screened by PCR, and the targeted mutation was confirmed by DNA sequencing. All four founders carried the desired mutation in the heterozygous state.

Heterozygous founder mice were bred with WT C57BL/6N mice. Genotyping was performed by PCR using the following primers: forward, 5′-CCGGCTCCTCACTAGAAAG-3′; reverse, 5′- ATGAACACCGCACAATTCC-3′. Male heterozygous *Stb*-KI mice were backcrossed to WT C57BL/6N mice for at least four generations to reduce the potential contribution of off-target CRISPR–Cas9 editing. Heterozygous mice were subsequently intercrossed to generate homozygous *Stb*-KI mice for experiments. Homozygous *Stb*-KI mice were viable and fertile and exhibited normal lifespans in both sexes.

Mice were housed in groups of 3–5 per cage under a 12-h light/12-h dark cycle (lights on at 6:00 a.m.), with ad libitum access to food and water. All animal experiments were performed in accordance with the *Guide for the Care and Use of Laboratory Animals* of the NIH. Animal Study Protocol (ASP) #1303 was approved by the Animal Care and Use Committees (ACUCs) of the National Institute of Neurological Disorders and Stroke (NINDS), the National Institute on Deafness and Other Communication Disorders (NIDCD), and the National Center for Complementary and Integrative Health (NCCIH), NIH.

### Antibodies and constructs

A purified rabbit polyclonal antibody against STB was custom-generated by GenScript USA Inc. Commercial primary antibodies were purchased from the following sources: βIII-tubulin (SYSY, 302304), Bassoon (Enzo Life Sciences, SAP7F407; SYSY, 141003 or 141118), synaptophysin (Santa Cruz Biotechnology, sc-9116 or sc-7568), PSD-95 (Thermo Fisher Scientific, MA1-045), GluR2 (Millipore, MAB397), gephyrin (SYSY, 147021), and KIF5 (Millipore, MAB1614). Alexa Fluor 488-, Alexa Fluor 546-, or Alexa Fluor 647-conjugated secondary antibodies were purchased from Invitrogen.

mApple-STB and mApple-KIF5B constructs were generated by cloning the corresponding coding sequences into the mApple-C1 vector under the control of the CMV promoter. Lentiviral vectors expressing BFP or BFP-STB were generated by replacing EGFP in pHR-hSyn-EGFP with the corresponding BFP or BFP-STB coding sequence. The pCMV-GFP-Bassoon construct was provided by Eckart Gundelfinger (Leibniz Institute for Neurobiology, Germany). All constructs were verified by DNA sequencing.

### Immunofluorescence and image acquisition

Mice were anesthetized and transcardially perfused with 1× PBS followed by 4% paraformaldehyde (PFA) in PBS. Brains were dissected, post-fixed overnight in 4% PFA, and cryoprotected in 30% sucrose for 3 days. Coronal brain sections (40 μm) were prepared using a Leica SM2010R sliding microtome, and 10-μm sections were prepared using a Leica CM3050 S cryostat. Sections were washed with PBS and blocked for 1 h at room temperature in blocking buffer containing 0.3% Triton X-100, 2.5% bovine serum albumin (BSA), and 10% goat serum in PBS. Sections were then incubated overnight at 4°C with primary antibodies diluted 1:250– 1:2,000 in blocking buffer. After three washes with PBS, sections were incubated with Alexa Fluor-conjugated secondary antibodies (1:400; Invitrogen) for 1 h at room temperature. Following additional PBS washes, sections were incubated with DAPI for 10 min to visualize nuclei, washed three additional times with PBS, and mounted using antifade mounting medium.

Images were acquired using a Leica microscope equipped with 40×/1.3- and 60×/1.4-NA oil-immersion objective lenses. Mean fluorescence intensity was measured to quantify synaptic marker abundance. For each WT control and *Stb*-*KI* pair, values from *Stb-KI* mice were normalized to those of the corresponding WT control. For each mouse, 5–7 images were acquired from each of two brain sections. Image-level measurements were first averaged within each section, and the two section-level averages were then averaged to obtain a single value per animal for statistical analysis.

### Primary cortical neuron cultures and transfection

Primary cortical neurons were prepared from embryonic day 18 (E18) mouse embryos obtained from timed matings of homozygous mice. Following papain dissociation, neurons were resuspended in plating medium consisting of Neurobasal medium supplemented with 0.5 mM GlutaMAX, 0.25 mg/mL insulin, 10% FBS, 2% B-27 supplement, and 0.1% 2-mercaptoethanol. Cells were plated onto poly-L-ornithine-coated (Sigma-Aldrich; 1:4 dilution in PBS) coverslips (12 or 25-mm in diameter). After 24 h, half of the culture medium was replaced with neuronal feeding medium consisting of Neurobasal medium supplemented with 2% B-27 and 0.5 mM GlutaMAX. Subsequently, half of the culture medium was replaced with fresh feeding medium every 3 days.

Neurons were transfected at DIV2 using the calcium phosphate method. Briefly, DNA/Ca²⁺ and phosphate solutions were mixed gently and incubated at room temperature for 20 min to allow precipitate formation before addition to the neuronal cultures. After 45 min, coverslips were washed with prewarmed DMEM and returned to their original culture dishes containing the conditioned culture medium. Live-cell time-lapse imaging was performed 3-4 or 7-9 days after transfection, as indicated for individual experiments. In some experiments, neurons were transduced with the corresponding lentiviruses.

### Live neuron imaging and analysis

Axons were identified by their characteristic morphology, including long, thin processes of relatively uniform diameter, growth cones, and sparse branching. Distal segments of isolated axons that could be clearly distinguished from neighboring processes were selected for live-cell imaging. Axons with crossing or fasciculated processes were excluded from analysis. Transfected neurons were transferred to Tyrode’s buffer containing 10 mM HEPES, 10 mM glucose, 1.2 mM CaCl₂, 1.2 mM MgCl₂, 3 mM KCl, and 145 mM NaCl (pH 7.4). Cells were maintained at 37°C using an air-stream incubator during imaging. Live-cell imaging was performed using a Zeiss LSM 880 Airyscan confocal microscope equipped with a 40×/1.3-NA oil-immersion objective. GFP-Bassoon images were acquired at 0.5 frames/s for 120 frames, whereas DsRed-Mito images were acquired at 0.2 frames/s for 120 frames. Kymographs were generated using ImageJ to quantify cargo motility. Cargos that remained stationary throughout the recording period were classified as immobile, whereas those exhibiting a net displacement of >5 μm were classified as motile. Presynaptic cargo transport was quantified from three independent experiments. Bassoon flux was defined as the number of anterogradely moving GFP-Bassoon-labeled cargos passing through a 100-μm axonal segment during the 4-min recording period.

### Immunofluorescence of cultured neurons

Cultured neurons were fixed at room temperature for 30 min in PBS containing 4% paraformaldehyde and 4% sucrose (Sigma-Aldrich). Cells were washed three times with PBS for 5 min each, permeabilized with 0.1% Triton X-100 (Sigma-Aldrich) for 15 min, and blocked for 1 h in PBS containing 5% goat serum and 2% bovine serum albumin (BSA; Sigma-Aldrich). Cells were then incubated overnight at 4°C with primary antibodies diluted in blocking buffer. After three washes with PBS, cells were incubated with fluorophore-conjugated secondary antibodies for 1 h at room temperature. Following three additional washes with PBS, neurons were mounted using Fluoro-Gel antifade mounting medium (Electron Microscopy Sciences) and imaged.

### Dendritic spine density and morphology

Dendritic spine density and morphology of Golgi-impregnated pyramidal neurons in the prefrontal cortex (PFC) and hippocampal CA1 region were analyzed using a Nikon Ti2 microscope equipped with a 60× oil-immersion objective, a motorized stage, and NeuroExplorer software (MicroBrightField Inc.). For each genotype, at least 13 dendritic segments from different neurons were randomly selected from three pairs of 2-month-old male mice. Distal basal dendritic segments longer than 50 μm and located more than 60 μm from the soma were selected for spine density and morphological analyses. Spine length was measured from the tip of the spine head to its junction with the dendritic shaft. Spines were classified as filopodia (>2 μm in length), long-thin spines (>1 μm in length and <0.2 μm in head diameter), thin spines (<1 μm in length and <0.2 μm in head diameter), stubby spines, mushroom spines, or branched spines. Filopodia, long-thin, thin, and stubby spines were classified as immature, whereas mushroom and branched spines were classified as mature.

For cultured-neuron analyses, neurons were transfected with the mApple-C1 plasmid using the calcium phosphate method at DIV10, and dendritic spine density was assessed at DIV19 or DIV 21.

### Lentivirus production

HEK293T cells were transfected with the lentiviral transfer vector, psPAX2, and pMD2.G packaging plasmids at a ratio of 4:2:1 to produce lentiviral particles. At 24 h after transfection, the culture medium was replaced with 7 mL of UltraCULTURE medium. Virus-containing supernatants were collected at 48 and 72 h after transfection and centrifuged at 1,500 rpm for 5 min to remove cellular debris. The clarified supernatants were then subjected to ultracentrifugation at 90,000 × *g* for 1.5 h. The supernatants were carefully removed, and the viral pellets were resuspended in PBS. Concentrated viral preparations were aliquoted and stored at −80°C until use.

### Co-immunoprecipitation

To detect association between syntabulin and KHC, an immunoprecipitation assay was performed. Brain tissues from WT and *Stb-KI* mice were collected and homogenized in lysis buffer (25 mM Tris pH 7.4, 150 mM NaCl, 1 mM EDTA, 0.1% NP-40, 5% glycerol) supplemented with a protease inhibitor cocktail tablet (Roche, 11836170001). Homogenates were incubated with end-over-end rotation at 4°C for 1 hour, then centrifuged at 13,000 x g at 4°C for 20 minutes to remove insoluble material. The protein concentration of the resulting supernatants was determined using a BCA Protein Assay Kit (Thermo Fisher, 23227). Equal amounts of cleared brain homogenates (1 mg) were incubated with anti-STB antibody- or control IgG-coated Dynabeads Protein A (Thermo Fisher, 10001D) at 4°C for 3 hours with rotation. Following incubation, the beads were washed five times with ice-cold lysis buffer. Immunoprecipitated proteins were eluted by heating at 70°C in LDS sample buffer supplemented with 100 mM DTT. Proteins were separated by SDS-PAGE using NuPAGE 4-12% Bis-Tris gels and analyzed by immunoblotting with primary antibodies against kinesin heavy chain (Millipore Sigma, MAB1614), syntabulin (custom antibody generated by GenScript USA Inc.), and syntaxin 1 (Santa Cruz, sc-12736).

### Electrophysiology in acute mouse brain slices

Miniature and spontaneous excitatory postsynaptic currents (mEPSCs and sEPSCs), miniature and spontaneous inhibitory postsynaptic currents (mIPSCs and sIPSCs), AMPA receptor (AMPAR)-mediated excitatory postsynaptic currents (AMPAR-EPSCs), NMDA receptor (NMDAR)-mediated excitatory postsynaptic currents (NMDAR-EPSCs), and evoked inhibitory postsynaptic currents (eIPSCs) were recorded from acute prefrontal cortex (PFC) slices prepared from 8–10-week-old male mice. Long-term potentiation (LTP) and long-term depression (LTD) were assessed in acute hippocampal slices from age-matched male mice.

### Acute brain slice preparation

Coronal brain slices (350 μm thick) were prepared using a vibratome (VT1200S; Leica) in ice-cold dissection buffer containing (in mM): 230 sucrose, 26 NaHCO₃, 5 KCl, 1.25 NaH₂PO₄, 10 D-glucose, 1 ascorbic acid, 2 MgCl₂, and 0.5 CaCl₂. The buffer was continuously bubbled with 95% O₂ and 5% CO₂. Slices were recovered at 37°C for 30–60 min in artificial cerebrospinal fluid (ACSF) containing (in mM): 125 NaCl, 25 NaHCO₃, 2.5 KCl, 1.25 NaH₂PO₄, 10 D-glucose, 2 MgCl₂, and 2 CaCl₂, equilibrated with 95% O₂ and 5% CO₂. Slices were subsequently maintained at room temperature for an additional 30–60 min before recording.

### Acute brain slice recording conditions

During recording, slices were transferred to a recording chamber and continuously perfused with oxygenated ACSF at 28–30°C at a flow rate of 2 mL/min. Signals were acquired using a MultiClamp 700B amplifier and digitized with a Digidata 1440A interface controlled by pCLAMP 10.2 software (Molecular Devices). Data were analyzed using Clampfit 10.2 software (Molecular Devices). Signals were filtered at 2 kHz and sampled at 10–20 kHz. Unless otherwise specified, chemicals were purchased from Sigma-Aldrich.

### Whole-cell recordings in PFC slices

Layer 5 pyramidal neurons in the PFC were identified using differential interference contrast (DIC) illumination with an upright microscope (BX50WI; Olympus). Excitatory postsynaptic currents (EPSCs) were evoked by stimulating layer 2/3 neurons.

For mEPSC, sEPSC, AMPAR-EPSC, and NMDAR-EPSC recordings, glass recording pipettes (3–6 MΩ) were filled with an intracellular solution containing (in mM): 130 CsMeSO₃, 2.8 NaCl, 5 tetraethylammonium chloride (TEA-Cl), 20 HEPES, 0.4 EGTA, 2.5 MgATP, 0.25 Na₃GTP, and 5 QX-314 (pH 7.2–7.4, adjusted with CsOH; 285–295 mOsm).

For mIPSC, sIPSC, and eIPSC recordings, pipettes (3–6 MΩ) were filled with an intracellular solution containing (in mM): 140 CsCl, 2 MgCl₂, 0.05 EGTA, and 10 HEPES (pH 7.2–7.4, adjusted with CsOH; 285–295 mOsm). mEPSCs were recorded at a holding potential of −70 mV in the presence of 1 μM tetrodotoxin (TTX) and 100 μM picrotoxin (PTX) in the extracellular solution. mIPSCs were recorded in the presence of 1 μM TTX and 2 mM kynurenic acid. The amplitudes and frequencies of mEPSCs and mIPSCs were analyzed over 10-min recording periods. AMPAR- and NMDAR-mediated EPSCs were recorded at holding potentials of −70 mV and +40 mV, respectively, in the presence of 100 μM PTX. NMDAR-EPSC amplitudes were measured 50 ms after stimulus onset.

For action potential recordings, glass pipettes (3–6 MΩ) were filled with an intracellular solution containing (in mM): 130 potassium gluconate, 6 NaCl, 20 HEPES, 0.2 EGTA, 1 MgCl₂, 2 MgATP, and 0.3 Na₃GTP (pH 7.4, adjusted with KOH; 285–295 mOsm). Action potentials were elicited by injecting current steps ranging from 0 to 400 pA in 50-pA increments, with each step lasting 1 s.

For input–output analyses, EPSC and IPSC amplitudes were measured while the stimulation intensity was increased from 0 to 100 μA in 10-μA increments. For paired-pulse analyses, two identical stimuli were delivered at interstimulus intervals (ISIs) of 20 or 50 ms, and 5–10 sweeps were recorded at each interval. Series resistance was monitored but not compensated. Cells exhibiting a variation in series resistance of >25% during recording were excluded from analysis.

### Field potential recordings in hippocampal slices

Field excitatory postsynaptic potentials (fEPSPs) were evoked in the hippocampal CA1 region by stimulating Schaffer collateral fibers with a concentric bipolar electrode positioned near the stratum pyramidale of CA1 (0.1-ms pulse width). Synaptic responses were recorded using ACSF-filled glass microelectrodes (2–3 MΩ), and fEPSPs were quantified by measuring the initial response amplitude in CA1.

For input–output analyses, stimulation intensity was increased from 0 to 140 μA in 20-μA increments. For LTP and LTD experiments, stimulation intensity was adjusted to elicit an fEPSP amplitude corresponding to 50% of the maximal response. After a stable baseline was established for 20 min at a stimulation frequency of 0.033 Hz, responses were expressed as a percentage of baseline. LTP was induced by high-frequency stimulation (HFS; three trains of 100 pulses at 100 Hz, with 20-s intertrain intervals). LTD was induced by low-frequency stimulation (LFS; 900 pulses at 1 Hz for 15 min).

### Behavioral analysis

Male and female mice aged 2–3 months from at least two independent cohorts were used for behavioral testing. Mice within each experimental group were age matched. All tests were conducted in sound-attenuated rooms between 9:00 a.m. and 6:00 p.m. Mice were allowed to acclimate to the behavioral testing room for 1 h after transport before testing. Testing arenas and apparatuses were cleaned with 70% ethanol before testing and between animals.

### Open field test

Locomotor activity and exploratory behavior were assessed using the open field test. Individual mice were placed in the center of an open field arena (50 × 50 × 50 cm) and allowed to explore freely for 30 min. Movement was recorded by video tracking, and the total distance traveled was quantified using ANY-maze software.

### Rotarod test

Motor coordination and balance were assessed using an accelerating rotarod apparatus. Mice were placed on the rotating rod, which accelerated from 0 to 40 rpm over 5 min. Latency to fall was recorded as a measure of motor performance. Each mouse underwent three trials on a single day, with a 30-min intertrial interval. The mean latency across the three trials was used for analysis.

### Elevated plus maze test

Anxiety-like behavior was assessed using an elevated plus maze consisting of two open arms and two enclosed arms elevated 80 cm above the floor. Mice were placed in the center of the maze and allowed to explore freely for 5 min. Behavior was video recorded and analyzed using ANY-maze software. An arm entry was defined as entry of at least 85% of the animal’s body into an arm. The maze was cleaned with 70% ethanol between trials.

### Forced swim test

Depressive-like behavior was assessed using the forced swim test. Individual mice were placed in a Plexiglas cylinder (40 cm high × 15 cm in diameter) containing water at 23°C to a depth of 20 cm and allowed to swim for 6 min. Total immobility duration and the number of immobility episodes were quantified using ANY-maze software.

### Tail suspension test

Depressive-like behavior was assessed using the tail suspension test. Mice were suspended by the tail using adhesive tape positioned approximately 1 cm from the tail tip, with the animal suspended 15 cm above the bottom of the testing chamber. Each trial lasted 6 min, and immobility during the final 4 min was recorded. Immobility was defined as passive hanging without movement. Behavior was video recorded and analyzed using ANY-maze software.

### Sociability and social novelty preference test

Sociability and social novelty preference were assessed using a three-chamber social interaction apparatus, as previously described (Xiong et al., 2021; Yang et al., 2011). The apparatus consisted of a white rectangular box divided into three equal chambers (20 × 40 × 22 cm) by Plexiglas partitions containing rectangular openings (5 × 8 cm) that allowed free movement between chambers. Wire enclosures (7 cm internal diameter × 15 cm high) were placed in the two side chambers. The enclosures consisted of grid bars 5 mm in diameter and spaced 10 mm apart, allowing nose contact while preventing direct physical interaction. Age- and sex-matched control mice served as stimulus animals (Stranger 1 and Stranger 2).

Before testing, stimulus mice were habituated to the wire enclosures for 2 consecutive days. On the testing day, the experimental mouse was placed in the center chamber and allowed to explore the apparatus containing two empty enclosures for 5 min (habituation phase). For the sociability test, an unfamiliar mouse (Stranger 1) was placed in one enclosure, while the other enclosure remained empty. The test mouse was then allowed to explore all three chambers for 10 min. Sociability was assessed by measuring the time spent in each chamber and the duration of close interaction with the occupied and empty enclosures.

For the social novelty test, a second unfamiliar mouse (Stranger 2) was placed in the previously empty enclosure, while Stranger 1 remained in the original enclosure. The test mouse was allowed to explore the apparatus for an additional 10 min. Social novelty preference was assessed by measuring the time spent in each chamber and the duration of close interaction with the familiar (Stranger 1) and novel (Stranger 2) stimulus mice. Behavioral measurements were recorded manually. Attempts to climb over or behind the enclosures were not counted as social interactions. The apparatus was cleaned with 70% ethanol between trials to minimize olfactory cues.

### Repetitive behavior test

Repetitive behavior was assessed by measuring self-grooming activity. Individual mice were placed in a clean, empty cage without bedding and allowed to habituate for 10 min. Grooming behavior was then video recorded for 10 min. Self-grooming was defined as stroking or scratching the face, head, or body with the forelimbs or licking body parts. Total self-grooming duration during the observation period was quantified as a measure of repetitive behavior.

### Data acquisition and statistical analysis

Behavioral experiments were conducted and analyzed by researchers blinded to mouse genotype. Slice electrophysiology and immunofluorescence data were collected and analyzed without blinding. Statistical details, including the definition of *n* (biologically independent mice, neurons, or experiments), sample sizes, statistical tests, and exact *P* values, are provided in the corresponding figure legends. Experiments were independently repeated at least three times where applicable. Statistical analyses were performed using biologically independent replicates, as appropriate, with GraphPad Prism 10.

Comparisons between two groups were performed using unpaired two-tailed Welch’s or Student’s *t* tests, as appropriate. Multiple-group comparisons were performed using one-way ANOVA followed by Tukey’s multiple-comparisons test or two-way ANOVA or mixed-effects ANOVA followed by Sidak’s multiple-comparisons test, as appropriate. Data are presented as mean ± SEM or SD, as indicated in the figure legend. Statistical significance was defined as *P* < 0.05 (* *P* < 0.05, ** *P* < 0.01, *** *P* < 0.001, and **** *P* < 0.0001).

## Acknowledgments

The authors thank members of the Sheng laboratory for technical assistance and helpful discussions; Eckart Gundelfinger (Leibniz Institute for Neurobiology, Germany) for providing pCMV-GFP-Bassoon; the NHLBI Transgenic Mouse Core Facility for assistance with *stb-KI* mice generation; the NINDS Animal Health and Care Section; the NIMH Intramural Research Program Rodent Behavioral Core Facility for assistance with mouse behavioral analyses; and the NINDS Light Imaging Core for imaging support.

This research was supported by the Intramural Research Program of NINDS, National Institutes of Health (NIH ZIA NS003029 and ZIA NS002946 to Z-H.S.). The contributions of the NIH authors were made in the course of their official duties as NIH federal employees, are in compliance with agency policy requirements, and are considered Works of the United States Government. However, the findings and conclusions presented in this paper are those of the authors and do not necessarily reflect the views of the NIH or the U.S. Department of Health and Human Services.

Animal care and use were conducted in accordance with NIH guidelines and approved by the NIH, NINDS/NIDCD Animal Care and Use Committee.

## Author Contributions

GJX and ZHS conceptualized the study. GJX generated the *Stb-KI* mouse model and designed and performed the cell biological, synaptic physiology, and behavioral experiments. JCR performed biochemical analyses, and XTC analyzed axonal mitochondria transport. ZHS conceived and supervised the study and secured funding. GJX and ZHS wrote the manuscript.

