## Supplemental Figures 1 and 2 for "A *de novo Syntabulin* variant identified in an individual with autism causes synaptic and behavioral dysfunction by disrupting kinesin-1-dependent presynaptic cargo transport"

* Correspondence should be addressed to Z.-H. Sheng (shengz@ninds.nih.gov)


### Supplemental Figures

### Supplemental Figure 1

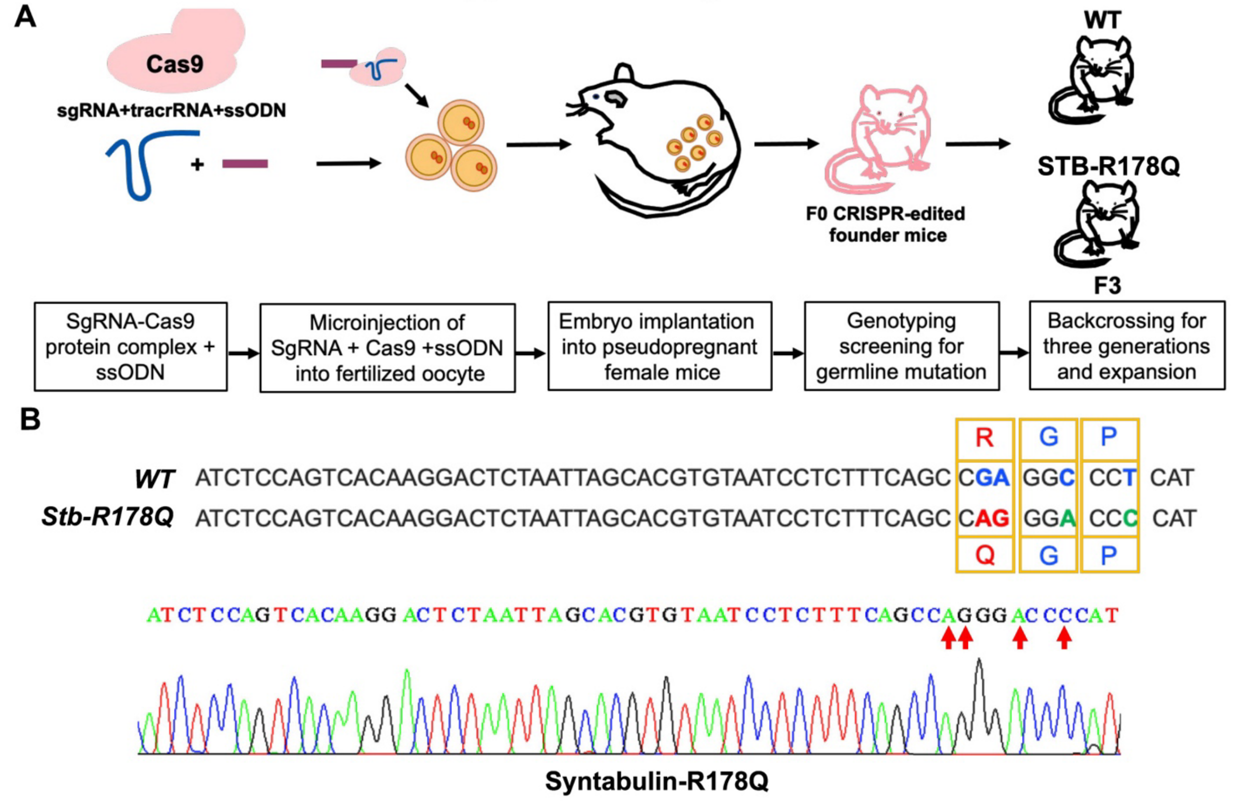


**Supplemental Figure 1. Generation of Syntabulin-R178Q knock-in *Stb-KI*) mice using CRISPR/Cas9-mediated genome editing.**

**(A)** Schematic illustrating the CRISPR/Cas9-mediated strategy used to generate *Stb-KI* mice. Preassembled Cas9/sgRNA ribonucleoprotein (RNP) complexes and a single-stranded oligodeoxynucleotide (ssODN) donor template were microinjected into fertilized oocytes, which were subsequently transferred into pseudopregnant female mice. F0 founder mice were genotyped to identify carriers of the *Stb-R178Q* knock-in allele. Heterozygous founders were backcrossed to WT mice for three generations, followed by colony expansion.

**(B)** Representative sequencing results confirming the *stb-R178Q* knock-in allele. The WT and *Stb-R178Q* sequences are shown above, with the nucleotide substitution highlighted in red. The sequencing chromatogram below confirms the targeted genomic alteration in *Stb-KI* mice.

### Supplemental Figure 2 (Xiong et al.,)

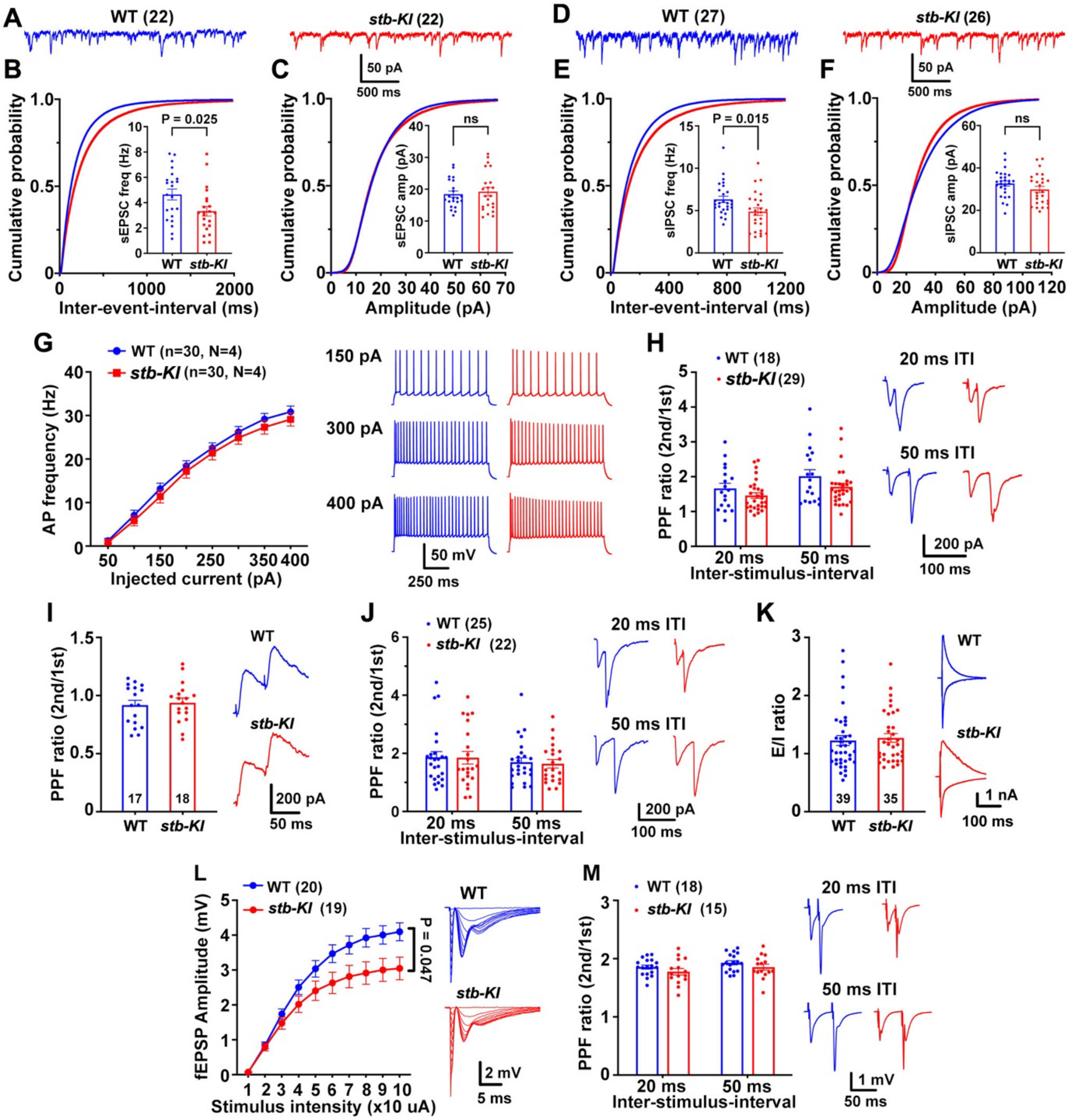


**Supplementary Figure 2. *Stb-KI* mice exhibit impaired synaptic transmission.**

(**A–C**) Representative sEPSC traces (**A**) and cumulative probability plots of inter-event intervals (**B**) and amplitudes (**C**) recorded from layer 5 pyramidal neurons in acute prefrontal cortex (PFC) slices from age-matched (8–10-week-old) male WT and *Stb-KI* mice. sEPSC frequency was significantly reduced in *Stb-KI* neurons ($P = 0.025$), whereas sEPSC amplitude was unchanged.

(**D–F**) Representative sIPSC traces (**D**) and cumulative probability plots of inter-event intervals (**E**) and amplitudes (**F**) recorded from layer 5 pyramidal neurons under the same conditions.

sIPSC frequency was significantly reduced in *Stb-KI* neurons ($P = 0.015$), whereas sIPSC amplitude was unchanged.

(**G**) Intrinsic excitability of PFC pyramidal neurons was unchanged in *Stb-KI* mice, as indicated by comparable action potential firing rates across the range of injected current ($n$ = number of slices; $N$ = number of mice).

(**H–K**) Paired-pulse ratio (PPR) analyses revealed no significant differences between WT and *Stb-KI* mice for AMPAR-mediated EPSCs (**H**), NMDAR-mediated EPSCs (**I**), or evoked IPSCs (**J**). The excitatory/inhibitory (E/I) ratio was also unchanged (**K**), indicating preserved short-term presynaptic responses and overall E/I balance.

**(L)** Representative traces (right) and input–output curves (left) of field EPSPs (fEPSPs) recorded in the hippocampal CA1 region. Synaptic responses were evoked by stimulating Schaffer collateral projections from CA3 to CA1 at increasing stimulus intensities. The input–output relationship was significantly reduced in *Stb-KI* mice (two-way ANOVA, main effect of genotype: $F_{1,37} = 4.211$, $P = 0.0473$).

**(M)** Paired-pulse ratio of fEPSPs recorded in the CA1 region were unchanged between WT and S*tb-KI* mice.

Data are presented as mean ± SEM. Sample sizes are indicated within the bars or in parentheses; experiments included 3–5 mice per genotype. Statistical significance was assessed using unpaired two-tailed Student’s *t*-tests (**A–K, M**) or two-way ANOVA with genotype as a factor (**L**).
